# Comparative and functional genomics reveal the *FBXO25* – AP-1 – HSP axis underlying heat tolerance

**DOI:** 10.64898/2026.12.26.776812

**Authors:** Yaping Wang, He Geng, Xiang Li, Jin Zhang, Zixuan Wang, Jumei Zheng, Man Deng, Changbo Ou, Shijun Li, Xiuping Wang, Jie Wen, Guiping Zhao, Qiao Wang

## Abstract

**Background:** With global climate warming, extreme heat increasingly threatens animal production and human health. Although animals have evolved complex physiological and molecular mechanisms to cope with heat stress, how genetic variation contributes to long-term adaptation to hot environments and individual differences in acute heat tolerance remains poorly understood.

**Results:** A large-scale heat-tolerance phenotyping resource comprising 2,623 chickens was established through three independent acute heat-stress challenges. Comparative population genomics of chicken breeds from contrasting thermal environments was integrated with multi-tissue transcriptomics, serum metabolomics, functional validation, and cross-population and cross-species analyses. *FBXO25* is identified as a key candidate gene associated with heat tolerance, showing strong selection signatures in heat-adapted breeds and a negative association between its expression and heat-tolerance time. rs15427043(A/C), a regulatory variant of *FBXO25*, is further identified. The rs15427043-AA genotype is associated with greater heat tolerance, whereas the C allele confers higher *FBXO25* regulatory activity. Metabolic and transcriptional signatures converge on a JUN/FOS–heat shock protein (HSP) stress-response network. Mechanistically, *FBXO25* promotes proteasome-dependent degradation of JUN and modulates activator protein 1 (AP-1)-mediated HSP expression. In humans and pigs, lower-*FBXO25*-expression cis-eQTL alleles are more frequent in populations from warmer regions, consistent with the chicken pattern and supporting potential cross-species conservation.

**Conclusions:** These findings link genetic signals associated with climatic adaptation to individual variation in acute heat tolerance and support an rs15427043–*FBXO25*–AP-1–HSP regulatory axis, providing molecular markers and regulatory targets for poultry breeding while highlighting potential molecular targets for human heat-stress prevention and intervention.

## Background

Heat stress represents a major biological challenge across species, with increasing consequences for animal production and human health under global climate warming. Poultry meat and eggs are major sources of dietary protein worldwide, and ambient temperature is one of the most important environmental stressors affecting poultry production [1, 2]. Heat stress occurs when heat dissipation is insufficient to offset endogenous heat production, disrupting thermal homeostasis [3]. While chickens possess intrinsic mechanisms to cope with elevated temperatures, decades of intensive selection for rapid growth and high productivity have substantially increased their metabolic load, making modern poultry increasingly vulnerable to thermal challenge. Acute or sustained heat exposure can therefore reduce growth and reproductive performance, impair immune function, and increase mortality [4, 5]. Consequently, heat stress imposes a considerable economic burden on the livestock industry, with annual losses in the United States estimated at US$1.69–2.36 billion, including approximately US$128–165 million in the poultry sector alone [6]. The controllable environmental conditions, well-characterized genetic backgrounds, and measurable individual responses to thermal challenge also make chickens a valuable model for dissecting the genetic and molecular basis of variation in heat tolerance.

The physiological response to heat stress is coordinated across the central nervous, endocrine, and peripheral metabolic systems. Thermal stimuli are detected by peripheral and visceral thermoreceptors and relayed to the hypothalamus, which integrates the thermal information and initiates adaptive neuroendocrine responses [7, 8]. Heat stress activates the hypothalamic-pituitary-adrenal (HPA) axis, inducing the release of corticotropin-releasing hormone (CRH), pituitary secretion of adrenocorticotropic hormone (ACTH), and the adrenal production of corticosterone. Corticosterone is the principal glucocorticoid in birds [9]. Elevated corticosterone alters hepatic metabolism, including gluconeogenesis and lipid and protein turnover, thereby reshaping circulating metabolite profiles [10]. In parallel, activation of the sympathetic-adrenal-medullary (SAM) axis promotes the release of catecholamines, increasing respiratory rate and cardiac output to facilitate heat dissipation, while also imposing metabolic stress on peripheral tissues such as the heart [11–13]. Together, these responses indicate that heat tolerance is a complex trait involving the coordinated regulation of neural perception, endocrine output, and peripheral tissue remodeling.

Modern chicken breeds are descended from the red junglefowl at least 4000 years ago [14]. Following domestication, human-mediated dispersal introduced chickens into diverse climatic regions, where long-term natural and artificial selection shaped genetically distinct breeds adapted to local thermal environments [15, 16]. As a result, substantial variation in heat tolerance exists among chicken breeds, highlighting the rich genetic diversity available for genetic improvement of thermotolerance [17]. Breeds originating from tropical regions generally exhibit greater thermotolerance than those from temperate climates[18]. For example, under acute heat stress (35 ± 1 °C for 8 h), Qilin chickens show stronger heat tolerance and less tissue injury than Sanhuang chickens [19]. Likewise, under chronic heat stress, Lingshan chickens from the tropical monsoon region of Guangxi, China, display lower heterophil-to-lymphocyte ratios, higher numbers of CD3+ and CD4+ T lymphocytes, and milder inflammatory responses than commercial white-feathered broilers [20]. Breed-dependent differences have also been reported in serum corticosterone and *HSP70* expression following heat exposure [21]. Candidate genes such as *TSHR* and pathways related to galactose and amino sugar metabolism, have been implicated in heat tolerance[22, 23]. Collectively, these findings support an important genetic contribution to thermal adaptation [24]. However, most previous studies have focused on interbreed divergence, whereas variation in heat tolerance among individuals within the same breed, and the genetic architecture underlying such variation, remain largely unexplored. More importantly, it remains unclear whether genetic variants associated with long-term climatic adaptation also contribute to individual variation in acute heat tolerance within populations. The functional variants and molecular mechanisms through which these genetic differences influence transcriptional regulation, metabolic responses, and cellular stress pathways are also largely unresolved. Integrating population genomics and genome-wide association studies (GWAS) with multi-tissue transcriptomics, metabolomics, and functional validation therefore provides a powerful strategy to connect genetic variation with heat-tolerance phenotypes and their underlying molecular mechanisms.

To address these knowledge gaps, we investigated the shared genetic basis and regulatory mechanisms linking long-term adaptation to high-temperature environments across breeds with within-population variation in acute heat tolerance (Fig 1). A large-scale heat-tolerance phenotyping resource comprising 2,623 chickens was established through three independent acute heat-stress challenges. Integrating comparative population genomics, GWAS, multi-omics analyses, and functional validation identified *FBXO25* and the candidate regulatory variant rs15427043 as key factors associated with heat tolerance and further revealed an *FBXO25*-centered JUN/AP-1–HSP regulatory axis. Key genetic associations were further validated in independent chicken populations, while cross-species analyses in humans and pigs assessed their broader biological relevance. Together, this framework systematically dissected the genetic and molecular basis of heat-tolerance variation, providing candidate functional variants and regulatory targets for poultry breeding and insights into human heat-stress responses and intervention.

**Fig 1.**
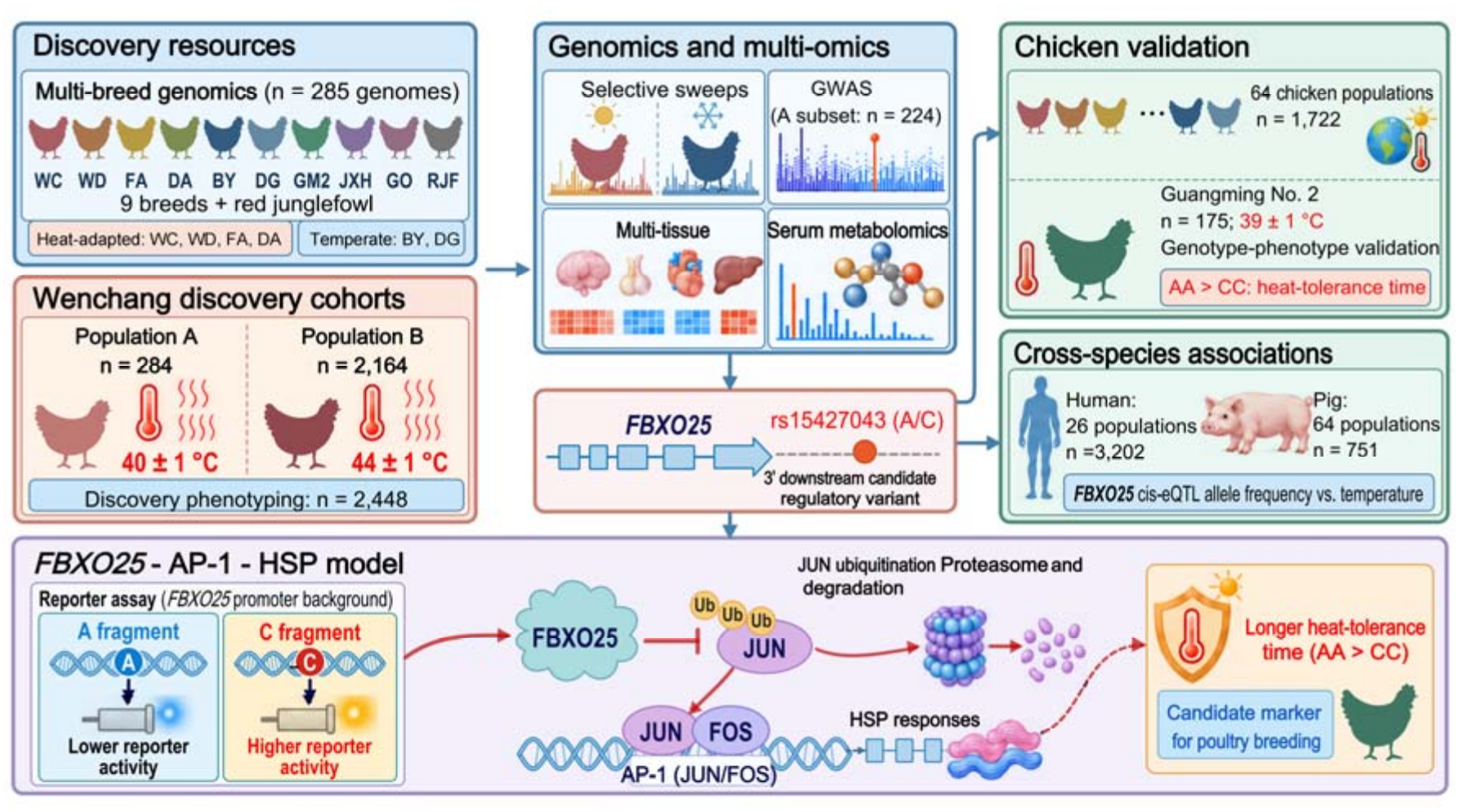
Integrative framework for investigating genetic and molecular variation in chicken heat tolerance. Multi-breed population genomics was performed using 285 chickens representing nine breeds and red junglefowl, together with two Wenchang chicken discovery cohorts subjected to independent acute heat-stress challenges (Population A, n = 284, 40 ± 1 °C; Population B, n = 2,164, 44 ± 1 °C). Selective sweep analysis, GWAS (n = 224), multi-tissue transcriptomics, and serum metabolomics converged on *FBXO25* and the candidate regulatory variant rs15427043 (A/C). The variant was further evaluated in two independent chicken validation datasets: 1,722 chickens from 64 populations for allele frequency–climate association analysis and 175 Guangming No. 2 broilers exposed to 39 ± 1 °C for genotype–phenotype validation, in which the AA genotype was associated with longer heat-tolerance time than the CC genotype. Exploratory cross-species analyses further assessed temperature-associated allele-frequency patterns of *FBXO25* cis-eQTLs in humans (3,202 individuals from 26 populations) and pigs (751 individuals from 64 populations). Functional assays showed higher regulatory activity of the rs15427043-C allele and supported FBXO25-mediated ubiquitination and proteasome-dependent degradation of JUN, thereby modulating JUN/FOS-mediated AP-1 activity and downstream HSP-related stress responses. Together, these analyses support an rs15427043–*FBXO25*–JUN/AP-1–HSP regulatory model underlying variation in chicken heat tolerance and identify rs15427043 as a candidate marker for heat-tolerant breeding.

## Results

### Genetic divergence and population structure of chicken populations

To investigate the population genomic basis of thermal adaptation, we analyzed 285 genomes representing red junglefowl (RJF) and nine chicken breeds with distinct climatic and breeding backgrounds. These included four tropical indigenous breeds, Wuding (WD), Wenchang (WC), Fayoumi (FA), and Dradrawi (DA); two temperate indigenous breeds, Beijing You (BY) and Dagu (DG); and three commercial breeds, Guangming No. 2 (GM2), Jingxing Yellow (JXH), and Golden Montazah (GO; Fig 2a, Table S1). Phylogenetic trees and principal component analysis (PCA) grouped RJF, high-temperature adapted breeds, low-temperature adapted breeds, and commercial breeds into separate clusters (Fig. 2b, c). Consistent with this, ADMIXTURE supported substantial ancestral differentiation across populations, with the lowest cross-validation error at *K* = 10 (Fig. 2e). Although linkage disequilibrium (LD) decay patterns were broadly similar among populations, commercial lines showed slower LD decay than locally adapted indigenous breeds, consistent with reduced effective population size and intensive breeding histories (Fig. 2d).

**Fig 2.**
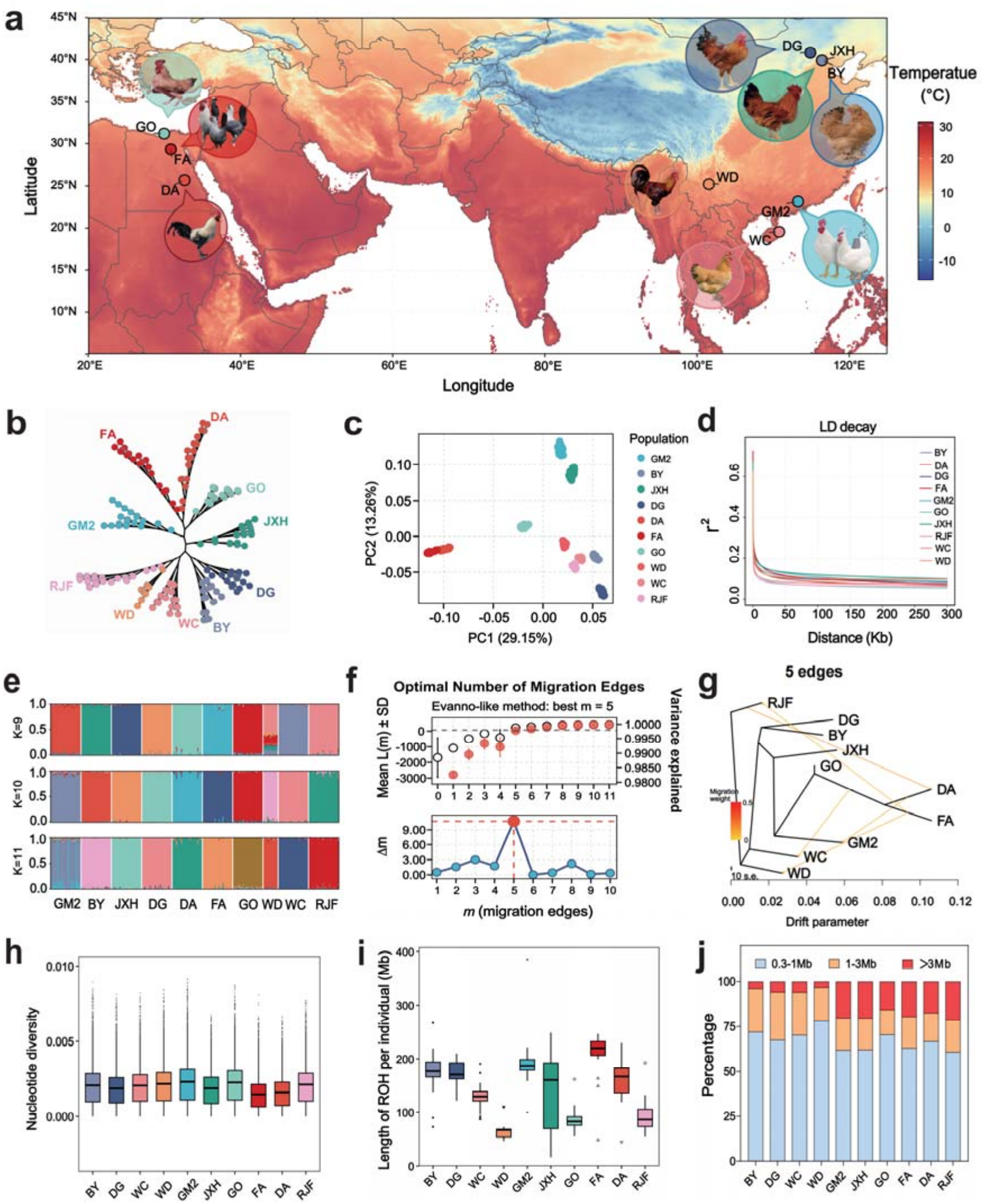
Geographic distribution, population genetic structure, and genomic diversity features of different chicken populations. (a) Geographic sampling locations of the populations, with the background color scale representing the mean environmental temperature during 1970 – 2000. (b) Phylogenetic tree constructed from genome-wide SNPs. (c) PCA showing genetic differentiation among populations. (d) LD decay curves for each population, showing the decay of r² with increasing physical distance between SNPs. (e) ADMIXTURE barplots of ancestral component proportions at K = 9, 10, and 11. (f) Log-likelihood and explained variance changes from TreeMix under different numbers of migration edges m. (g) Inferred population divergence and gene flow network from TreeMix- migration edges shown as colored arrows, where the horizontal axis corresponds to genetic drift, arrow direction indicates gene flow direction, and color reflects migration weight. (h) Genome-wide nucleotide diversity (π) across all populations. (i) Distribution of total ROH lengths (Mb) per individual in each population. (j) Proportion of ROH segments in different length categories (0.3 – 1 Mb, 1 – 3 Mb, and >3 Mb) for each population. Population genomic analyses included 285 chickens, comprising WD (n = 15) and WC, FA, DA, BY, DG, GM2, JXH, GO, and RJF (n = 30 per population).

Genome-wide nucleotide diversity varied across the ten populations, with the highest values observed in GM2 and GO, intermediate values in WD, RJF, BY, WC, JXH, and DG, and the lowest values in DA and FA (Fig. 2h). Runs of homozygosity (ROH) analysis showed that FA and GM2 had the greatest total ROH lengths (211.57 Mb and 191.53 Mb, respectively), whereas WD and RJF had substantially lower totals (64.45 Mb and 90.74 Mb, respectively). Across populations, most ROH segments were short (0.3 – 1 Mb). In contrast, long ROH segments (>3 Mb) were proportionally more abundant in GM2 and JXH (20.28% and 20.36%, respectively) than in WD and BY (3.27% and 3.94%, respectively), consistent with intensive selection in commercial lines (Fig. 2i, j). TreeMix analysis recapitulated the genetic relationships among the temperate (BY, DG), humid tropical (WC, WD), and arid tropical (FA, DA) groups and revealed notable migration signals (Fig. 2f, g).

Domestic chickens dispersed with human migration into diverse geographic regions and gradually adapted to different climatic environments [25]. During long-term natural and artificial selection, chickens accumulated genetic variants that contributed to adaptation to adverse environments [26]. Such adaptive changes often leave signatures of selection in specific genomic regions [24]. The correspondence between population structure and climatic origin is consistent with climatic adaptation contributing to genomic differentiation, together with demographic history and breed formation. These patterns provide a population-genomic basis for further identifying loci associated with adaptation to high-temperature environments [27].

### Genome-wide scanning of ggenes underlying high-temperature adaptation

To dissect the genetic basis of heat adaptation, we performed analysis of multi-breed selective sweeps and an extreme-phenotype sweep within Wenchang chickens (Fig. 3a). Temperate breeds BY and DG were pooled as reference (BYDG), while humid-hot (WC, WD) and dry-hot (FA, DA) breeds were designated WCWD and FADA, respectively. Separately, 2,164 Wenchang chickens were subjected to 44 ± 1 °C (mean tolerance time 70.23 ± 20.32 min, CV = 28.94%; Table S2). Based on heat-tolerance time, individuals in the top and bottom 10% were designated as the high-heat-resistance group (HHR) and low-heat-resistance group (LHR), respectively. A total of 131 individuals were randomly selected from each group for whole-genome resequencing (Fig. S1a, b; Table S3). For each of the three comparisons (WCWD vs. BYDG, FADA vs. BYDG, HHR vs. LHR), we applied four statistics (*F_ST,_* π-ratio, XP-CLR and XP-EHH) using a sliding-window approach. Windows with scores in the genome-wide top 5% were defined as candidate selective regions. Within each comparison, the candidate selective regions and corresponding genes identified by the four statistics were then merged as union sets. We observed clear genome-wide differentiation signals in all three comparisons (Fig. 3b – d), implying detectable genetic basis for both long-term climate adaptation and within-population heat-tolerance variation.

Intersecting the candidate gene sets from the three comparisons (WCWD vs. BYDG, FADA vs. BYDG and HHR vs. LHR) yielded 449 shared positively selected genes (PSGs; Fig. 3e). These genes were not specific to any single group; rather, they were supported by selection signals associated with humid-hot adaptation, dry-hot adaptation and high heat tolerance within Wenchang chickens. Gene Ontology analysis showed that PSGs were enriched in synapse- and neurite-related terms (e.g., postsynaptic membrane, glutamatergic synapse, dendrite, axon, ion transmembrane transport and glutamate receptor activity; Fig. 3f). Kyoto Encyclopedia of Genes and Genomes (KEGG) analysis further highlighted pathways linked to cardiovascular regulation, cellular stress responses, cell adhesion and extracellular matrix (ECM) remodeling, including adrenergic signaling in cardiomyocytes, mitogen-activated protein kinase (MAPK) signaling, cell adhesion molecules, cardiac muscle contraction, and glycosaminoglycan biosynthesis (*P* <  0.05; Fig. 3g). These results suggest coordinated involvement of neural, cardiovascular and cellular homeostasis pathways in heat adaptation.

**Fig 3.**
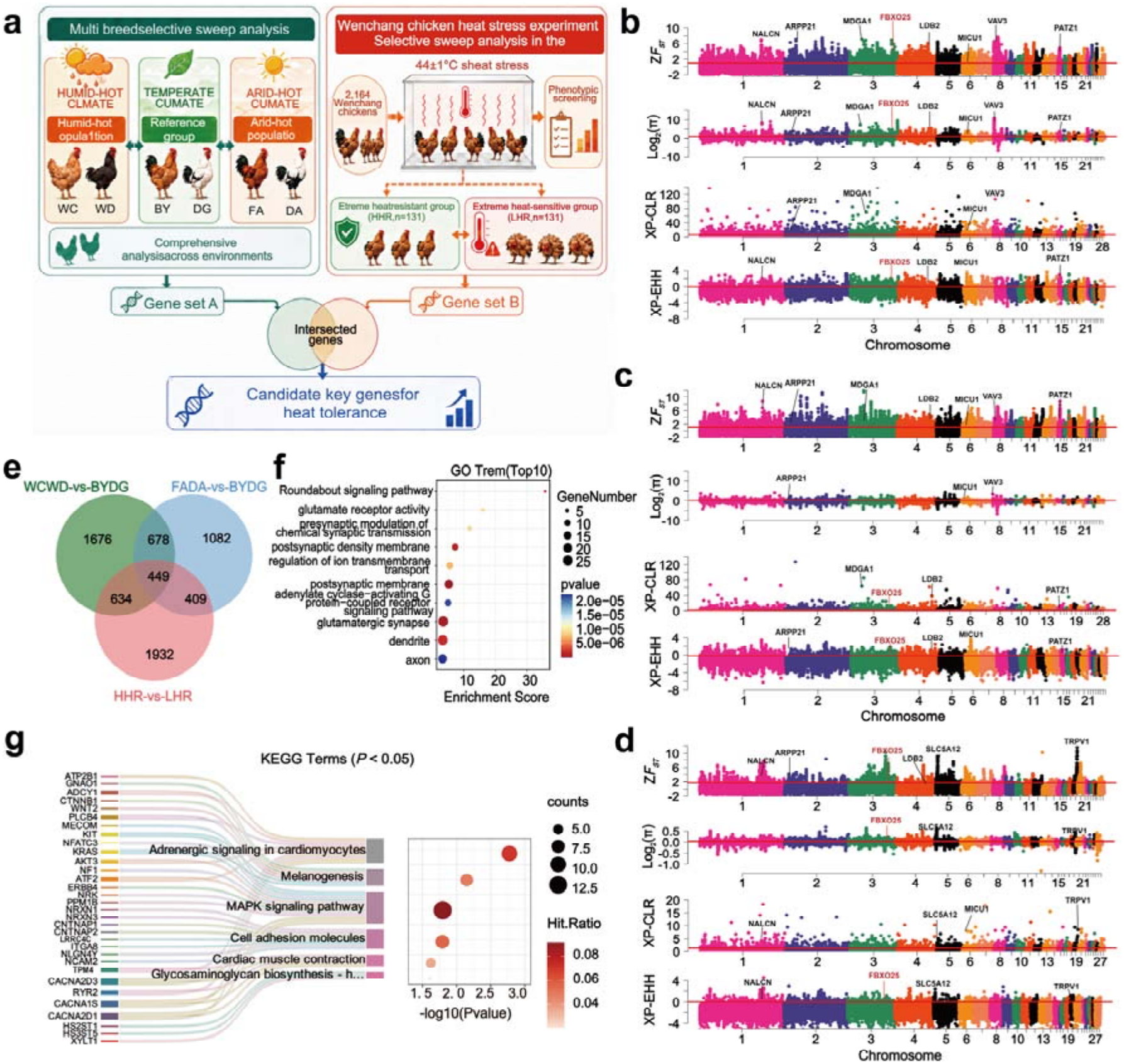
Selective sweep signals associated with high-temperature adaptation and heat-tolerance variation. (a) Schematic of the selective sweep strategy. (b–d) Genome-wide distribution of selection signals measured using *ZF_ST_*, log2(π ratio), XP-CLR, and XP-EHH for FADA versus BYDG (b; n = 60/60), WCWD versus BYDG (c; n = 45/60), and HHR versus LHR (d; n = 131/131). FADA combines Fayoumi and Dradrawi chickens; WCWD combines Wenchang and Wuding chickens; BYDG combines Beijing You and Dagu chickens. HHR and LHR groups were selected from 2,164 phenotyped Wenchang chickens. Red horizontal lines indicate the top 5% threshold used to define candidate selective windows for each statistic. Within each comparison, candidate genes identified by the four methods were merged as a union set. (e) Venn diagram showing the overlap of candidate selected genes from WCWD versus BYDG, FADA versus BYDG, and HHR versus LHR; 449 shared positively selected genes (PSGs) were retained. (f) Gene Ontology enrichment analysis of the PSGs; the x axis represents the enrichment score, and color denotes the P value. (g) KEGG pathway enrichment analysis of the PSGs; the x axis represents −log10(P value), and color denotes the proportion of input genes mapped to each pathway (Hit.Ratio). Dot size in (f) and (g) indicates the number of genes in each term or pathway.

### Putative genetic variants and candidate genes associated with heat tolerance

Selection signals often reflect the combined effects of environmental adaptation, breed formation and demographic history, making it difficult to directly identify the key genes or regulatory elements that determine individual heat tolerance. We therefore performed a GWAS of heat-tolerance phenotypes in Wenchang chickens, a local breed that has long inhabited tropical environments. Wenchang chickens were subjected to heat stress (40 ± 1 °C; Fig. S2a, Table S4), and we collected genomic and phenotypic data for a total of 224 individuals. Accounting for population structure using the first three principal components as covariates (Fig S2b), we identified 19 associations exceeding the suggestive threshold of *P* < 3.9447 × 10⁻⁷ (Fig. 4a, Table S5). The top GWAS signal mapped to chr3:91.535 – 91.635 Mb, harboring *FBXO25.* Integrating these GWAS candidate genes with 449 PSGs identified from our multi-breed and HHR-vs-LHR sweeps yielded three shared candidates: *FBXO25*, *NALCN* and *MCU* (Fig. 4b). We did not identify any missense variants within these genes, so we then checked their expression patterns. Significant negative correlations between gene expression and heat-tolerance time were observed in the hypothalamus, liver, and heart (*P* < 0.05), with *FBXO25* showing the strongest correlation (Fig. S2c–f). Furthermore, the *FBXO25* locus showed consistent selective signatures across heat-adapted breed comparisons and HHR-vs-LHR analyses (Fig. 4c), supporting its potential role in thermal adaptation and individual heat tolerance variation. Together, these results prioritized *FBXO25* as the strongest candidate associated with individual variation in heat tolerance.

**Fig 4.**
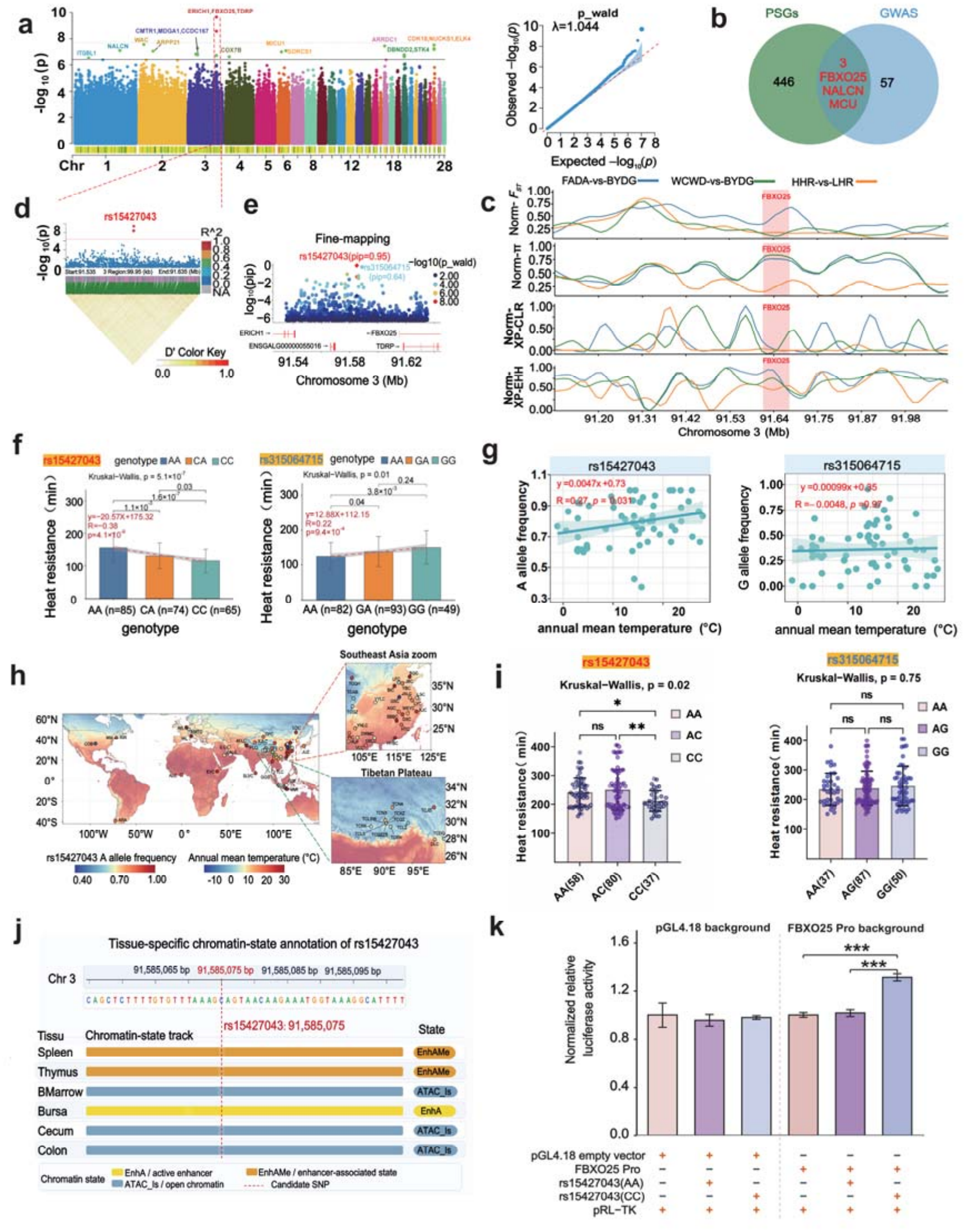
Genetic and functional analyses implicate *FBXO25* and rs15427043 in chicken heat tolerance. (a) Manhattan(left) and quantile–quantile plots(right) of heat-tolerance GWAS in 224 Wenchang chickens exposed to 40 ± 1 °C. (b) Overlap of GWAS candidates and shared PSGs. (c) *FBXO25*-region selection signals, min–max normalized within each comparison to 0–1 and LOESS-smoothed. Comparisons in b–c were FADA vs BYDG (n = 60/60), WCWD vs BYDG (n = 45/60), and HHR vs LHR (n = 131/131); shading marks *FBXO25*. (d) Regional association and LD around rs15427043. (e) Fine-mapping of the candidate region at Chr3:91.535–91.635 Mb. (f) Heat-tolerance time by rs15427043 genotype (AA, n = 85; AC, n = 74; CC, n = 65) and rs315064715 genotype (AA, n = 82; AG, n = 93; GG, n = 49). (g) Correlations between rs15427043-A and rs315064715-G allele frequencies and WorldClim mean annual temperature during 1970–2000 across 64 chicken populations with available geographic and temperature data. Solid lines indicate fitted trends. (h) Geographic distribution of rs15427043-A allele frequency across the same 64 chicken populations, overlaid with WorldClim mean annual temperature during 1970–2000. Enlarged maps show Southeast Asia and the Tibetan Plateau. (i) Genotype–phenotype validation of rs15427043 (AA, n = 58; AC, n = 80; CC, n = 37) and rs315064715 (AA, n = 37; AG, n = 88; GG, n = 50) in an independent Guangming No. 2 white-feather broiler population. (j) Tissue-specific chromatin-state annotation of rs15427043 across 23 adult chicken tissue types based on the chicken regulatory element atlas. The dashed red line indicates the candidate SNP. (k) Dual-luciferase activity of rs15427043 alleles in empty-vector and FBXO25-promoter backgrounds (n=4). Group differences were assessed using the Kruskal–Wallis test followed by Dunn’s pairwise comparisons. Bars show mean ± SD. Significance levels are indicated as follows: * *P* < 0.05, ** *P* < 0.01, and *** *P* < 0.001.

*FBXO25* encodes an F-box protein that functions as a substrate-recognition component of the SKP1–CUL1–F-box protein (SCF) E3 ubiquitin ligase complex, thereby promoting the ubiquitination and proteasome-dependent degradation of target proteins [28, 29]. We then examined variants within the *FBXO25* region, and identified two variants, rs15427043 (A/C; chr3:91585075 bp) and rs315064715 (G/A; chr3:91588802 bp), with posterior inclusion probabilities of 94.98% and 64.23%, respectively (Fig. 4d, e; Table S6). Genotype – phenotype analysis showed that rs15427043-AA/AC individuals had significantly longer heat-tolerance time than rs15427043-CC (*P* = 5.10 × 10⁻⁷), whereas rs315064715-GG/GA showed a milder effect than rs315064715-AA (*P* = 0.01; Fig. 4f). The frequency of rs15427043-A allele was positively correlated with mean annual temperature at breed origins (R = 0.27, *P* = 0.03; Fig. 4g, h) and enriched in breeds from warmer regions (Table S7). In contrast, rs315064715-G showed no such correlation (*P* = 0.97; Fig. 4g; Fig. S2g). An independent validation cohort of Guangming No. 2 broilers also confirmed a significant association with heat tolerance solely for rs15427043 (*P* = 0.02, AA > CC), but not for rs315064715 (*P* = 0.75; Fig. 4i).

Chromatin profiling across 23 adult tissues showed that rs15427043 was within enhancer-like regions that were active in spleen, thymus, bone marrow, bursa, cecum and colon (Fig. 4j), whereas rs315064715 was largely silent or repressed (Fig. S2h). Dual-luciferase assays showed that the rs15427043-C allele significantly increased reporter activity only in the presence of the promoter construct, with no effect in the empty vector (Fig. 4k). Consistent with the inverse relationship between *FBXO25* expression and heat tolerance, this indicates that the C allele reduces thermal tolerance via *FBXO25* transcriptional upregulation. Together, these results demonstrate that rs15427043 is a key regulatory variant driving *FBXO25*-mediated heat tolerance in chickens.

### Identification of serum metabolites associated with heat tolerance

To investigate the metabolic basis of heat tolerance, Wenchang chickens from two independent populations were exposed to 40 ± 1 °C (population A) or 44 ± 1 °C (population B). Cumulative endpoint rates from 1 to 4 h ranged from 1.06% to 75.35% in A, compared with 37.38% to 100% in B (Table S8). Kaplan-Meier analysis confirmed significantly higher survival in A (log-rank *P* < 0.0001; Fig. S3a). To characterize metabolic features associated with heat tolerance, we profiled serum metabolites at 0, 2 and 4 h and constructed orthogonal partial least-squares discriminant analysis (OPLS-DA) models separately for survivors and endpoint-reached individuals. Both models exhibited clear group discrimination and robust performance (survival model: R²Y = 0.85, Q² = 0.76; endpoint model: R²Y = 0.98, Q² = 0.79; Fig.5a, b, e, f), with permutation tests confirming stability and no overfitting (Fig. 5c, g).

The top 1% metabolites by variable importance in projection (VIP) score were retained for each model (Fig. 5d, h). Differential metabolite analysis identified 177 and 43 differentially abundant metabolites in the 2 L vs. 2 D and 4 L vs. 4 D comparisons, respectively, with 21 shared between the two time points (Fig. 5i, j). Integration with OPLS-DA-selected features yielded 115 candidate records, representing 104 unique metabolic features after deduplication by feature ID (Fig.5k). KEGG enrichment revealed pathways related to apoptosis, necroptosis, histidine metabolism, arginine biosynthesis, butanoate metabolism, ascorbate and aldarate metabolism and the tricarboxylic acid (TCA) cycle (Fig. 5l).

To narrow down key biomarkers, least absolute shrinkage and selection operator (LASSO) regression with 200 resampling iterations repeatedly selected 25 of the 104 metabolites (Fig. 5m, n), seven of these had AUC > 0.70 (Fig. 5o). After combining these metabolites with those mapped to significantly enriched metabolic pathways, 15 metabolites were retained. Trend analysis retained 13 of the 15 candidate metabolites for subsequent linear regression analysis, of which nine were significantly associated with heat-tolerance time (*P* < 0.05; Fig. S3b, c). Comparing baseline (pre-stress) metabolite levels between high- and low- tolerance individuals revealed significant differences for eight metabolites (10,20-dihydroxyeicosanoic acid, 3-methoxypropylamine, hydantoin-5-propionic acid, N-acetyl-D-phenylalanine, N-stearoyl proline, oxoglutaric acid, sphingosine and stearic acid; *P* < 0.05; Fig. S3d), whereas Aleprylic acid showed no baseline difference but increased more strongly after heat exposure in tolerant individuals. Ultimately, nine metabolites (the above eight plus Aleprylic acid) were retained, which is likely to be a key serum biomarkers associated with chicken heat tolerance.

### Molecular networks underlying heat tolerance differences

Heat tolerance is a typical complex trait involving coordinated regulation across multiple tissues. To dissect the molecular basis of variation in heat-stress tolerance, we performed transcriptomic analysis of the hypothalamus, hypophysis, heart and liver from individuals in the L2, D2, L4 and D4 groups. Sample correlation and principal component analyses showed good reproducibility within each tissue, and the survival and endpoint groups after heat exposure were clearly separated (Fig. S4a, b). We identified 156, 220, 988 and 560 DEGs in the hypothalamus, hypophysis, heart and liver, respectively (Fig. S4c – e). Among these, 55 DEGs were shared across all four tissues (Fig. 6e). KEGG enrichment analysis showed that apoptosis, MAPK signaling and Toll-like receptor signaling were significantly enriched in all four tissues (*P* < 0.05, Fig. S5a – d). Gene Ontology analysis further showed that chaperone binding was commonly enriched across the hypothalamus, hypophysis, heart and liver (Fig. S6).

**Fig 5.**
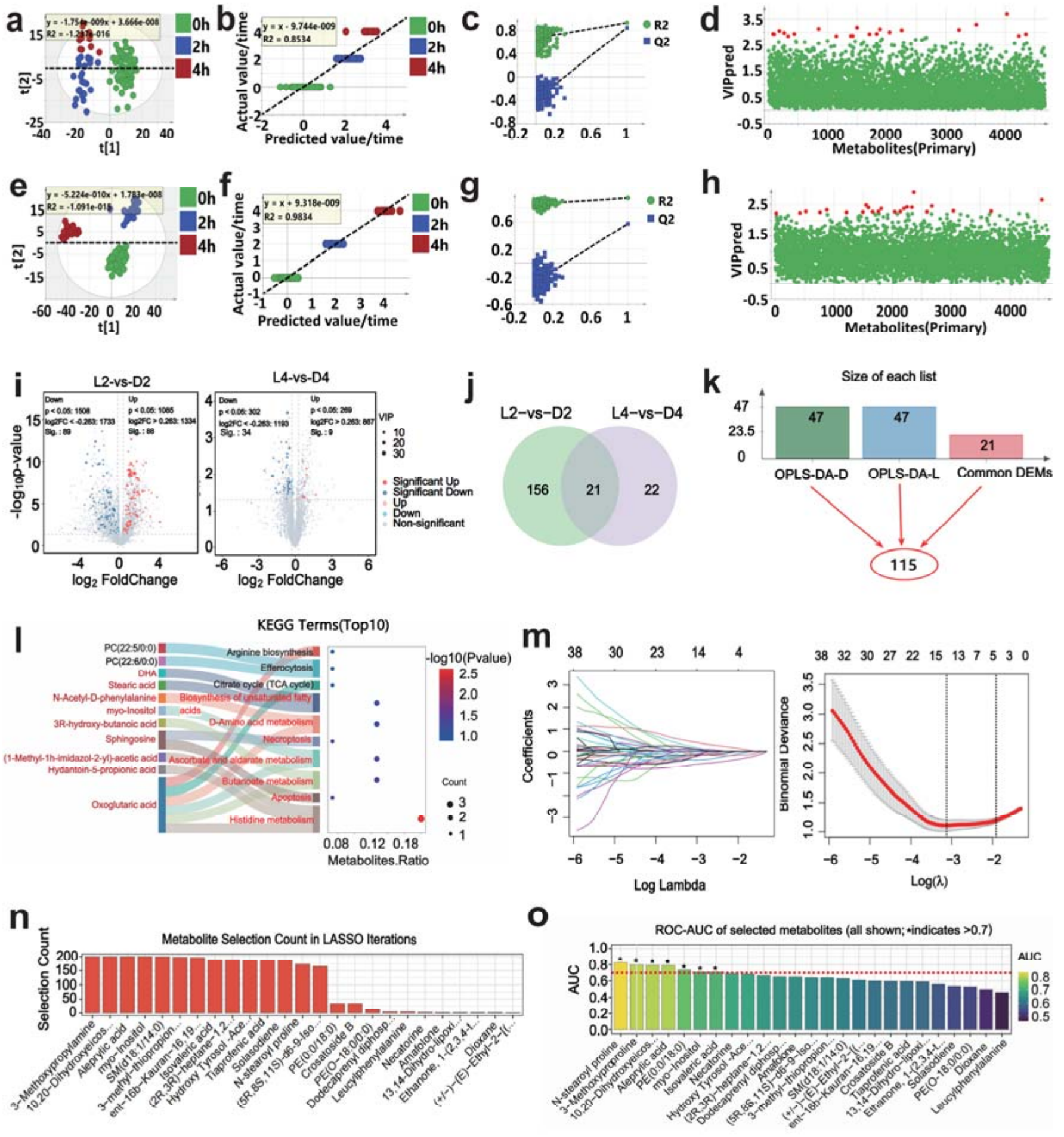
Multivariate metabolomics analysis and candidate metabolite screening. (a) OPLS-DA score plot for serum samples collected at 0, 2, and 4 h from chickens in the survival state, based on 100 serum measurements (0 h, n = 62; L2, n = 26; L4, n = 12). Dashed ellipses indicate 95% confidence intervals. (b) Scatter plot of observed vs predicted response values for the OPLS-DA model in the survival state. (c) Permutation test of the survival-state OPLS-DA model based on 200 permutations. (d) VIP score plot of metabolites from the survival-state OPLS-DA model. Red points indicate metabolites ranked in the top 1% by VIP score. (e) OPLS-DA score plot for serum samples collected at 0, 2, and 4 h from chickens in the endpoint state, based on 107 serum measurements (0 h, n = 62; D2, n = 26; D4, n = 24). Dashed ellipses indicate 95% confidence intervals. (f) Scatter plot of observed vs predicted response values for the endpoint-state OPLS-DA model. (g) Permutation test of the endpoint-state OPLS-DA model based on 200 permutations. (h) VIP score plot of metabolites from the endpoint-state OPLS-DA model. Red points indicate metabolites ranked in the top 1% by VIP score. (i) Volcano plots of differential metabolites for L2 vs D2 (n = 26/26, left) and L4 vs D4 (n = 12/24, right). (j) Venn diagram showing the overlap of differential metabolites. (k) Workflow for candidate differential metabolite screening based on the differential metabolite sets. (l) Top 10 enriched KEGG pathways. (m) LASSO coefficient paths and tenfold cross-validation binomial deviance. (n) Selection frequencies over 200 resampling iterations. (o) ROC-AUCs of selected metabolites; the dashed line and stars indicate AUC = 0.70 and AUC > 0.70, respectively. Analyses in m–o used the same 83 post-exposure samples (endpoint, n = 45; survivor, n = 38).

**Fig 6.**
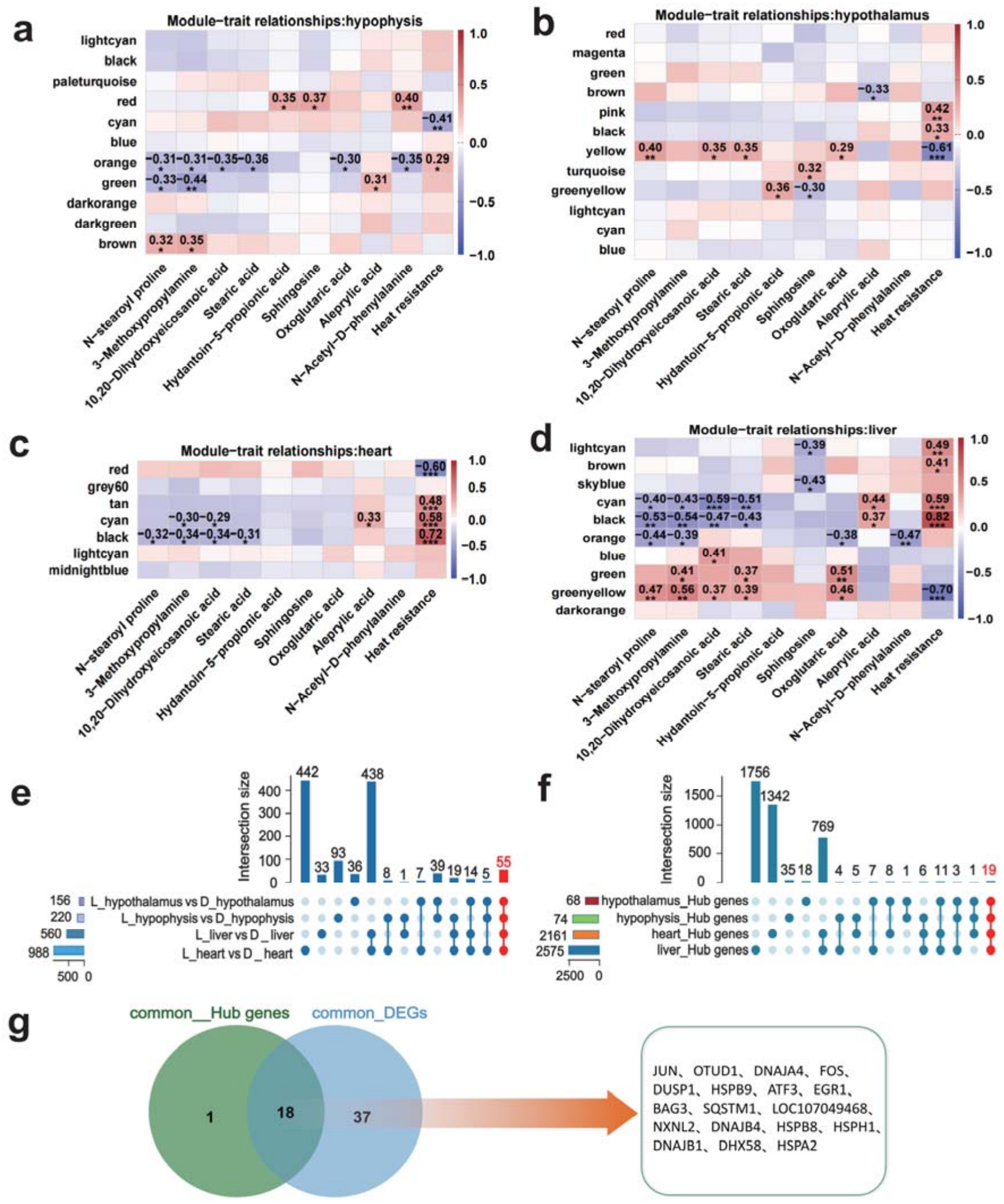
Multi-tissue transcriptome analysis identifies candidate genes associated with heat tolerance. (a–d) Module–trait relationship heatmaps for the hypophysis (n = 47), hypothalamus (n = 47), heart (n = 48), and liver (n = 30), respectively. Numbers and colors indicate module–trait correlation coefficients. * *P* < 0.05, ** *P* < 0.01, *** *P* < 0.001. (e) UpSet plot showing the overlap of DEGs identified between the survival and endpoint groups across the four tissues. The underlying RNA-seq dataset comprised 60 hypothalamus, 58 hypophysis, 60 heart, and 41 liver samples. Connected dots indicate tissue combinations contributing to each intersection, and red dots denote DEGs shared across tissues. (f) UpSet plot showing the overlap of hub genes from WGCNA key modules across the four tissues. (g) Venn diagram showing the overlap between cross-tissue shared hub genes and cross-tissue shared DEGs.

To investigate the assocaition between transcriptomic changes and metabolic phenotypes, we performed weighted gene co-expression network analysis (WGCNA) using the concentrations of the nine key metabolites and heat-stress status as the trait matrix (Fig. S7a – d). Across the four tissues, we identified 68 significant heat-tolerance-related modules (*P* < 0.05), comprising 3,985 module hub genes (Fig. 6a – d). Intersecting cross-tissue shared hub genes with cross-tissue shared DEGs yielded 18 high-confidence candidate genes: *JUN*, *FOS*, *ATF3*, *DUSP1*, *EGR1*, *HSPB8*, *HSPH1*, *DNAJB1*, *DNAJA4*, *DNAJB4*, *HSPA2*, *BAG3*, *SQSTM1*, *OTUD1*, *DHX58*, *NXNL2*, *HSPB9* and *LOC107049468* (Fig. 6f, g). These genes are mainly involved in AP-1 transcriptional regulation, HSP responses, proteostasis, autophagy and immune stress responses, suggesting that they may constitute a core transcriptional network underlying variation in chicken heat tolerance.

### *FBXO25* interacts with *JUN* to modulate AP-1 aactivity and heat-stress responses

In heat-tolerance-associated co-expression networks (hypothalamus, hypophysis, heart and liver), *JUN* and *FOS* showed high connectivity (Fig. 7a; Fig. S8a – c). *FBXO25* expression was significantly negatively correlated with *JUN*, *FOS* and multiple heat-shock protein/chaperone genes across most tissues (Fig 7b), and its expression pattern was opposite to that of *JUN/FOS* in the heart and liver under different heat-stress states (*P* < 0.05; FigS8d – g). Cross-omics KEGG comparison identified recurrent pathways containing *FBXO25*, *JUN* and *FOS*, including MAPK, ErbB, FoxO, mitophagy, focal adhesion, tight junction, C-type lectin receptor and gonadotropin-releasing hormone (GnRH) signaling, further supporting their involvement in heat-tolerance regulatory networks (Fig. 7c). Co-immunoprecipitation (Co-IP) assays confirmed that GFP-*JUN* and Myc-*FOS* form heterodimers (Fig 7d). Flag-FBXO25 specifically co-precipitated with GFP-*JUN* but not with Myc-FOS (Fig. 7e, f). Increasing Flag-*FBXO25* dose-dependently reduced GFP-JUN protein levels (Fig. 7g), while *FBXO25* knockdown did not alter *JUN* mRNA (Fig. 7h), indicating post-translational regulation. The proteasome inhibitor MG132 partially restored GFP-*JUN* upon *FBXO25* co-expression (Fig. 7i), and co-transfection of HA-ubiquitin, GFP-*JUN* and Flag-*FBXO25* markedly increased ubiquitin smears in *JUN* immunoprecipitates (Fig. 7j). Thus, *FBXO25* interacts with *JUN* and triggers its ubiquitin-dependent proteasomal degradation.

**Fig 7.**
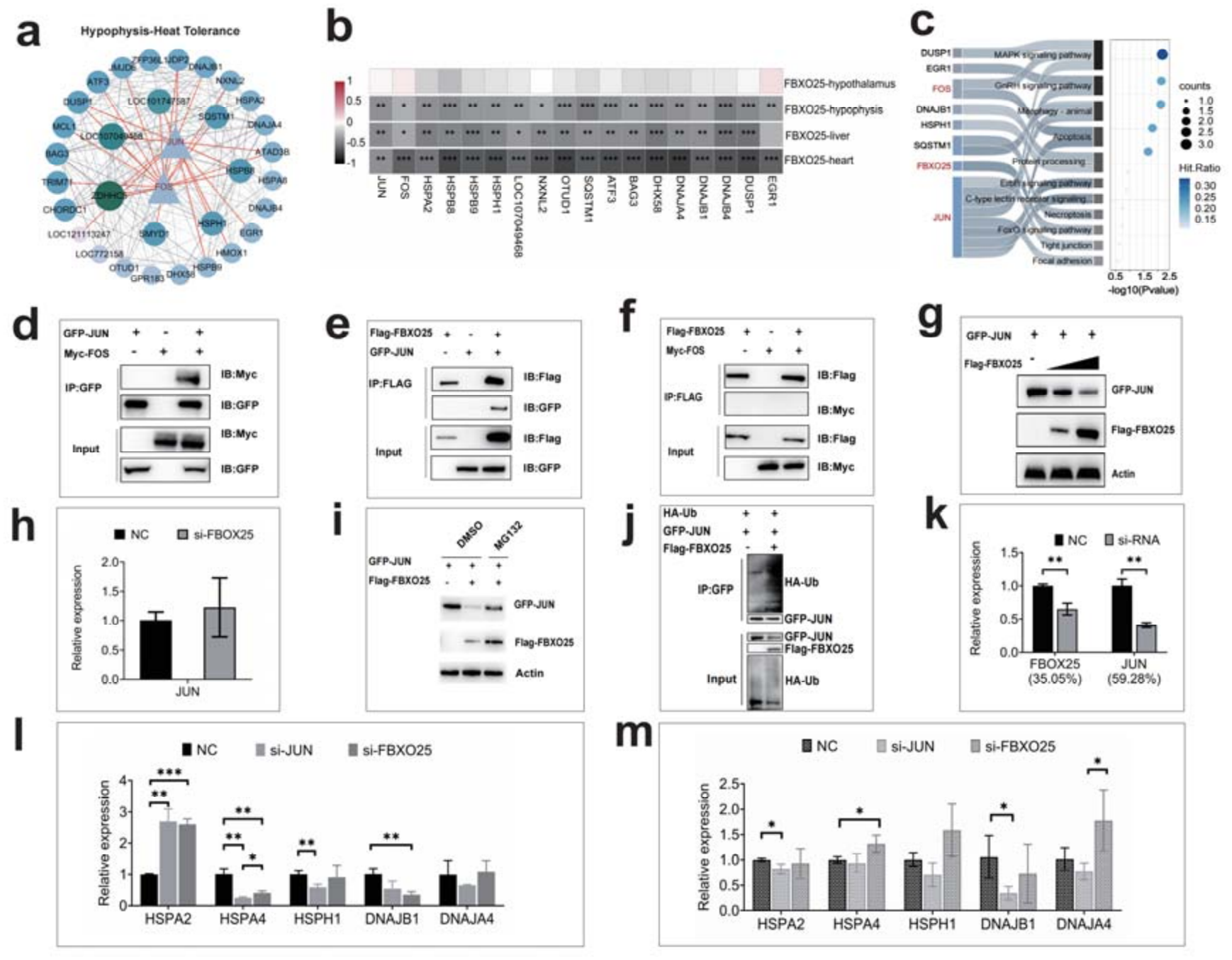
Multi-omics integration reveals *FBXO25*-related regulatory networks and expression differences. (a) Heat-tolerance-associated co-expression network in the hypophysis. Node size and color intensity indicate degree; red edges indicate co-expression links of JUN/FOS with other genes, which are highlighted as key genes. (b) Spearman correlation heatmaps of FBXO25 with 18 transcriptome-derived candidate genes in the hypophysis (n = 58), hypothalamus (n = 60), heart (n = 60), and liver (n = 41). Colors indicate correlation coefficients; asterisks denote significance. (c) Integrated KEGG enrichment linking recurrent pathways and associated genes across metabolomics, multi-breed PSGs, transcriptomics, Wenchang PSGs and GWAS. (d) Co-immunoprecipitation assay showing that GFP-JUN co-precipitated Myc-FOS (n = 3). (e) Co-immunoprecipitation assay showing that GFP-JUN was detected in anti-Flag immunoprecipitates after co-expression of Flag-FBXO25 and GFP-JUN (n = 3). (f) Co-immunoprecipitation assay examining the interaction between Flag-FBXO25 and Myc-FOS, with no obvious co-precipitation signal detected under the same condition (n = 3). (g) Dose-dependent regulation of *JUN* protein abundance by *FBXO25* (n = 3). (h) Effect of *FBXO25* knockdown on *JUN* expression, based on three biological replicates per treatment group (n = 3). (i) Effect of proteasome inhibitor treatment on FBXO25-mediated *JUN* degradation (n = 3). (j) *FBXO25* promotes *JUN* ubiquitination (n = 3). (k) siRNA-mediated knockdown efficiency of *FBXO25* and *JUN* (n = 3). Values in parentheses on the x axis indicate the knockdown efficiency of the corresponding genes. (l) Effects of *JUN* or *FBXO25* knockdown on the expression of heat stress-responsive genes under basal conditions (n = 3). (m) Effects of *JUN* or *FBXO25* knockdown on heat stress-responsive gene expression under heat-stress conditios (n = 3). Bar plots show mean ± SD. Statistical comparisons were performed using two-tailed unpaired *t*-tests. Statistical significance was defined as *P* < 0.05, with significance levels indicated as follows: * *P* < 0.05, ** *P* < 0.01, and *** *P* < 0.001.

Knockdown of *JUN* (59.28%) or *FBXO25* (35.05%) (*P* < 0.01; Fig. 7k) using siRNA showed that under normal conditions, *JUN* knockdown significantly reduced *HSPA4* and *HSPH1* (*P* < 0.01), with *DNAJB1* and *DNAJA4* showing decreasing trends, whereas *HSPA2* was significantly increased (*P* < 0.01). Compared with *JUN* knockdown, *FBXO25* knockdown resulted in higher expression of *HSPA4*, *HSPH1* and *DNAJA4*, with *HSPA4* reaching significance (*P* < 0.05) (Fig. 7l). Under heat stress, *JUN* knockdown significantly reduced *HSPA2* and *DNAJB1* (*P* < 0.05), whereas *FBXO25* knockdown resulted in significantly higher *HSPA4* and *DNAJA4* expression than *JUN* knockdown (*P* < 0.05; Fig. 7m). Collectively, these data support a model in which *FBXO25* promotes proteasome-dependent degradation of JUN and modulates AP-1-associated heat-stress responses.

### Cross-species concordance of *FBXO25* regulation in heat-stress responses

To examine whether the relationship between low *FBXO25* expression and enhanced heat tolerance in chickens is conserved across species, we further analyzed the relationship between the frequencies of lower-*FBXO25*-expression alleles and environmental temperature in humans and pigs. In humans, 3,202 individuals from 26 populations were included[30]. These populations were assigned to 24 representative geographic locations (Fig S9a). Among 915 *FBXO25* cis-eQTL records across 27 tissues[31], 592 (64.7%) were consistent with the predicted direction (Fig. S9c), of which 333 (56.3%) showed significant positive correlations with temperature (*P* < 0.05; Fig. 8a–c). The strongest pattern was observed in the hypophysis, where 93 of 98 eQTLs (94.9%) were significant, followed by skeletal muscle (13/14, 92.9%) and heart left ventricle (9/10, 90.0%). Given the central role of the hypophysis in the HPA axis, this pattern supports a link between *FBXO25* regulation and heat-stress responses.

**Fig 8.**
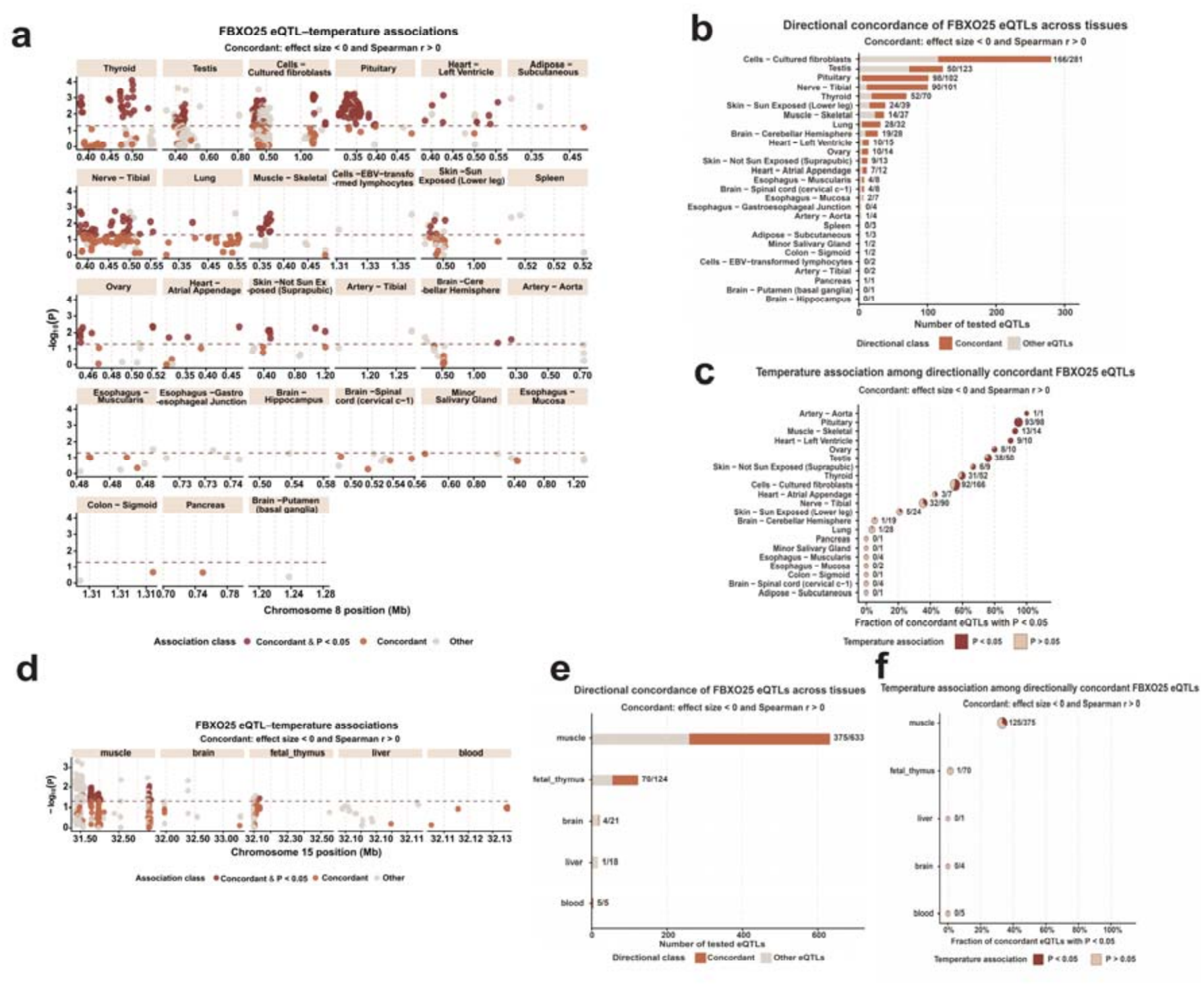
Cross-species temperature associations of *FBXO25* cis-eQTLs in humans and pigs. (a) Associations between human *FBXO25* cis-eQTLs and annual mean temperature across tissues. Allele-frequency estimates were derived from 3,202 individuals from 26 populations represented by 24 geographic locations, with n = 24 location groups per Spearman correlation. A total of 915 tissue–variant associations across 27 tissue categories were analyzed. Directionally concordant eQTLs were defined as variants with effect size < 0 and Spearman ρ > 0; those with *P* < 0.05 were highlighted separately. (b) Numbers of directionally concordant and other *FBXO25* cis-eQTLs across 27 human tissue categories, based on 915 tissue–variant associations. (c) Proportion of the 592 directionally concordant human tissue–variant associations showing significant positive associations with annual mean temperature (*P* < 0.05). (d) Associations between porcine *FBXO25* cis-eQTLs and annual mean temperature across tissues. Allele-frequency estimates were derived from 751 pigs from 64 populations. A total of 801 tissue–variant associations, corresponding to 766 unique variants across five tissue categories, were analyzed, with n = 64 populations per Spearman correlation. (e) Numbers of directionally concordant and other porcine *FBXO25* cis-eQTLs across five tissue categories, based on 801 tissue–variant associations. (f) Proportion of the 455 directionally concordant porcine tissue–variant associations showing significant positive associations with annual mean temperature. Spearman correlation was used for all temperature-association analyses.

In pigs, 751 individuals from 64 local pig populations were included from a genomic resource comprising 2,445 pigs[32]. These populations were assigned to 64 representative geographic locations (Fig. S9b). Among 801 *FBXO25* cis-eQTL records across five tissues[33], 455 (56.8%) were consistent with the predicted direction (Fig. S9d), of which 126 (27.7%) showed significant positive correlations with temperature (*P* < 0.05; Fig. 8d–f), predominantly in muscle (125/375, 33.3%). Together, these results show that alleles associated with lower *FBXO25* expression tend to occur at higher frequencies in populations from warmer regions in both humans and pigs, consistent with the pattern observed in chickens.

## Discussion

Global climate warming has posed a severe challenge to poultry production. In this study, we integrated comparative population genomics, transcriptomics, serum metabolomics, GWAS and functional assays, and systematically dissected the genetic basis of high-temperature adaptation and individual variation in heat tolerance in chickens. By integrating genomic comparisons between high-temperature-adapted and temperate-adapted chicken breeds with within-breed comparisons of extreme heat-tolerance individuals, we prioritized candidate genes supported by both long-term climatic adaptation and within-breed heat-tolerance variation. The 449 shared candidate selected genes were mainly enriched in pathways related to neural regulation, cardiovascular function and cellular stress responses, indicating that chicken heat adaptation is not restricted to a single heat shock response, but instead involves coordinated regulation of thermosensory, circulatory and cellular homeostasis systems [10]. Such multi-system coordination may provide an important physiological basis for maintaining homeostasis and productive performance under long-term high-temperature environments.

Based on multi-breed selective sweep analyses and GWAS, the strongest signals converged on the Chr3:91.535 – 91.635 Mb region overlapping *FBXO25*. Notably, the heat-tolerance-associated rs15427043-A allele was supported by cross-population allele-frequency analysis during chicken thermal adaptation and was further validated in an independent GM2 heat-stress population, with *FBXO25* prioritized as the key candidate in this locus. *FBXO25* belongs to the F-box protein family and functions as a substrate-recognition subunit of the SCF (SKP1-CUL1-F-box) E3 ubiquitin ligase complex[28]. It assembles with components such as *SKP1* and *CUL1* to form an SCF complex with ubiquitin ligase activity [34], and is highly expressed in tissues including the brain, liver and intestine, indicating broad roles in stress and signal regulation [35–37]. We showed that individuals with lower heat tolerance generally exhibited higher *FBXO25* expression, and that *FBXO25* expression was significantly negatively correlated with heat-tolerance time, suggesting that *FBXO25* may act as a stress-related negative regulator within this signaling network.

In addition to genetic variation, serum metabolite changes provide important clues for understanding differences in chicken heat tolerance. Heat stress can disrupt metabolic homeostasis, and serum metabolite profiles can reflect the physiological adaptive state of animals under high-temperature conditions [38]. Our metabolomic findings revealed that physiological differences associated with heat tolerance were already present before heat exposure. Individuals with high heat tolerance had lower basal sphingosine and stearic acid levels, indicating an association between pre-existing lipid metabolic states and subsequent stress susceptibility. Heat stress can disrupt lipid homeostasis, alter membrane structure, and promote oxidative damage and processes associated with cell death [39]. Sphingosine is a bioactive sphingolipid involved in cell signaling, growth, death and stress responses, and generally exhibits antiproliferative and proapoptotic effect [40]. Its phosphorylated derivative, sphingosine-1-phosphate, is generally associated with cell survival and proliferation; together, they constitute the “sphingolipid rheostat” that regulates cell fate [41].Thus, individuals with high heat tolerance may retain greater metabolic buffering capacity during heat challenge by maintaining lower sphingosine levels and more stable lipid homeostasis. Stearic acid, a saturated fatty acid, also contributes to cellular membrane structure and stability [42], whereas its excessive accumulation can induce endoplasmic reticulum stress, reactive oxygen species (ROS) production and apoptosis [43]. Consistent with this, individuals with low heat tolerance had higher basal stearic acid levels, which may reflect a greater lipid metabolic burden and increased susceptibility to cellular damage under sustained heat stress. Overall, lipid-related metabolites may serve as candidate indicators of heat tolerance, although their causal roles and predictive value require validation in independent populations.

Integrating multi-tissue differential expression analysis with WGCNA linked to key serum metabolites and heat-stress status further identified a set of molecular features associated with variation in heat tolerance. Heat-stress responses involve the central neuroendocrine system and multiple peripheral organs. Previous studies have shown that the hypothalamus integrates thermal information and coordinates metabolic, cardiovascular and immune responses through the HPA and SAM axes [8, 44, 45], whereas peripheral organs such as the liver and heart contribute to thermal homeostasis through metabolic reprogramming, circulatory adjustment and cellular stress response [8, 46, 47]. Consistent with this systemic mode of physiological regulation, we identified 18 shared response genes across the hypothalamus, pituitary, heart and liver, indicating that these tissues engage common molecular response programmes during heat stress. Among these genes, *HSPB8*, *HSPA2*, *HSPH1* and *HSPB9* encode heat shock proteins, whereas *DNAJA4*, *DNAJB4* and *DNAJB1* belong to the Hsp40/DnaJ co-chaperone family [48–51], highlighting proteostasis as a shared feature of the cross-tissue heat-stress response. Their consistent changes across multiple tissues further supports a central role for protein folding, protein stability and the clearance of damaged proteins in the coordinated response of different organs to thermal stress [52, 53]. In addition, coordinated expression changes in the AP-1 components *JUN* and *FOS* and the stress-responsive transcription factors *ATF3* and *EGR1* indicate the rapid engagement of stress-responsive transcriptional programmes across multiple tissues [54–57].

After integrating genetic variation, metabolic responses and transcriptional regulation, we further validated the mechanistic connection between *FBXO25* and the *JUN*/*FOS* – HSP stress-response network through functional assays. Previous study found that *FBXO25* promotes ubiquitination and proteasome-dependent degradation of the transcription factor ELK-1, thereby repressing ELK-1-mediated transcriptional activation of immediate early genes [28]. *FBXO25* induction can markedly reduce ERK1/2 phosphorylation independently of MEK1/2, whereas in *FBXO25*-knockout cells, PMA stimulation enhances ERK1/2 activation and cell proliferation, indicating that *FBXO25* is a negative regulator of the MAPK/ERK pathway [58] . These findings indicate that *FBXO25* can regulate stress-related signaling through protein degradation and modulation of MAPK/ERK activity. However, our functional experiments directly identified *JUN* as an interacting target of *FBXO25* and demonstrated that *FBXO25* promotes its ubiquitination and proteasome-dependent degradation. Based on the genetic, multi-omics and functional evidence, we therefore propose an rs15427043–FBXO25–JUN/AP-1–HSP regulatory axis underlying chicken heat tolerance. High ambient temperature is first perceived by thermoreceptors in the skin and viscera and by thermosensitive neurons in the hypothalamus [59–61]. These signals are rapidly amplified through neuroendocrine pathways such as the HPA axis [7, 62]. Acute or sustained heat stress increases mitochondrial ROS production and disrupts redox balance [63], inducing protein denaturation and endoplasmic reticulum stress and thereby impairing protein-folding homeostasis [64]. Accumulated ROS and protein damage further activate MAPK cascades such as p38 and JNK, as well as canonical stress pathways including FoxO signaling, promoting cell apoptosis [65, 66]. The AP-1 heterodimer formed by *JUN* and *FOS* then activates downstream stress-responsive transcriptional programmes that regulate multiple cellular processes, including differentiation and proliferation, and contribute to tissue repair and damage control [67–69]. Our results suggest that individuals carrying the rs15427043-CC genotype show enhanced *FBXO25* promoter activity, leading to increased *FBXO25* expression. Elevated *FBXO25* may promote more rapid ubiquitination and proteasome-dependent degradation of *JUN*, thereby limiting JUN/FOS (AP-1)-mediated stress-responsive transcription and downstream HSP responses. In contrast, individuals carrying the rs15427043-AA genotype show lower *FBXO25* promoter activity, which may reduce *JUN* degradation and allow more sustained AP-1-mediated transcription and HSP expression. Validation in both multi-breed populations and commercial broilers supports the association between the rs15427043-AA genotype and stronger heat tolerance.

Cross-population analyses in humans and pigs extended the comparison beyond chickens. In both species, some ALT alleles associated with lower *FBXO25* expression were more frequent in populations assigned to warmer representative geographic locations, consistent with the direction observed in chickens. The human pituitary signal is of particular interest given the gland’s role in HPA-axis-mediated neuroendocrine stress regulation, identifying a candidate tissue for functional studies. These population-level associations may be influenced by population structure, linkage among variants and geographic assignment; their relevance to heat tolerance and functional conservation therefore requires direct testing under controlled heat exposure.

Collectively, our study links long-term climatic adaptation with within-population variation in acute heat tolerance and supports a regulatory framework centered on the rs15427043–*FBXO25*–JUN/AP-1–HSP axis, in which rs15427043 modulates *FBXO25* expression, thereby influencing *JUN* protein stability and downstream AP-1/HSP-mediated stress responses. The concordant temperature-associated regulatory patterns observed in humans and pigs further suggest that *FBXO25* may represent a shared regulatory node in responses to thermal environments across species.

## Conclusion

This study systematically elucidated the genetic and molecular basis of heat tolerance in chickens, identifying *FBXO25* as a key regulatory gene, rs15427043 as a functional regulatory variant, and an rs15427043–*FBXO25*–JUN/AP-1–HSP regulatory axis associated with heat-tolerance variation. Integrating multi-population genomics with multi-omics analyses linked long-term climatic adaptation with within-population variation in acute heat tolerance, providing a systematic framework for dissecting complex thermotolerance traits and informing future breeding strategies and cross-species studies of thermal adaptation. These findings provide candidate functional variants and molecular targets for poultry breeding and new insights into the genetic regulation of thermal adaptation in mammals.

## Methods

### Animals, phenotype, and sample collection

We collected blood samples from 285 chickens representing different climatic origins and selection backgrounds for genomic DNA extraction and whole-genome resequencing.

To evaluate heat-stress responses in Wenchang chickens, two independent populations of 135-day-old Wenchang chickens (A and B), both obtained from Hainan Tanniu Wenchang Chicken Co., Ltd., were used. Population A consisted of 284 healthy males. For population A, heat stress was induced using diesel heating equipment, and the poultry house was maintained at 40 ± 1 °C with 60% relative humidity. The heat-stress endpoint was defined as collapse followed by failure to maintain a stable standing posture after manual assistance, resulting in immediate recollapse. Heat-tolerance time was defined as the duration from heat-stress onset to this endpoint. After excluding the 60 birds from the L2 and L4 groups that were sampled before reaching the heat-stress endpoint for scheduled multi-omics analyses, the remaining 224 chickens with complete heat-tolerance-time measurements were used for subsequent analyses requiring complete heat-tolerance-time phenotypes.

Population B was used for large-scale heat-stress phenotyping and included 2,164 Wenchang chickens, comprising 1,005 males and 1,159 females. Birds were subjected to heat stress at 44 ± 1 °C and 60% relative humidity using the same endpoint definition and phenotyping procedure as population A.

Guangming No.2 white-feather broilers were used as an independent single-breed validation population. A total of 175 healthy 42-day-old males were subjected to heat stress at 39 ± 1 °C and 60% relative humidity.

In addition, 1,722 individuals representing 64 chicken breeds worldwide were included as an independent multi-breed validation population, including Tibetan chickens, African indigenous chickens and Sri Lankan village chickens, among others (Table S9). Group definitions and sampling details are provided in Method S1. Based on the geographic origin of each breed in the independent multi-breed validation population, the mean annual temperature of the corresponding region during 1970–2000 was retrieved and compiled (Table S10).

### DNA extraction and genome re-sequencing

Whole-genome resequencing was performed on the Illumina HiSeq 2000 platform with a read length of 150 bp.In population B, 262 individuals with extreme heat-tolerance phenotypes (131 high-heat-resistance and 131 low-heat-resistance individuals) were selected from 2,164 Wenchang chickens with valid heat-stress phenotype records and resequenced at approximately 20× depth. These individuals were used for selective sweep analysis and also served as a reference panel for genotype imputation of the 10× resequenced samples from Wenchang chicken population A. DNA extraction, library preparation and sequencing depths are provided in Method S2.

### Sequence read mapping, SNP calling, quality control and annotation

After read filtering with fastp v0.22.0 [70], high-quality reads were aligned to the chicken GRCg6a reference genome using BWA v0.7.17 [71]. Alignments were processed using SAMtools v1.3.1 [72] and GATK v3.8 [73], and SNPs were called using the GATK UnifiedGenotyper module[73].

The representative-chicken dataset was filtered using PLINK v1.90 [74], retaining 1,086,787 SNPs for population structure and selection-signal analyses.

Genotypes of 224 Wenchang chickens in population A were imputed with Beagle v5.2 [75, 76], using the 262 extreme-phenotype chickens from population B as the reference panel. Subsequent PLINK v1.90 filtering retained 10,624,662 high-quality SNPs for GWAS. The full QC workflow and intermediate SNP counts are provided in Method S3.

### Population genetics analysis

Based on genome-wide quality-controlled SNP data, a distance matrix was generated using the distance-matrix command in PLINK v1.90, and a phylogenetic tree was constructed from this matrix using MEGA v11.0.13 [77]. Genetic structure and clustering were inferred with ADMIXTURE v1.3.0 by testing a series of assumed ancestral population numbers (K) with incremental increases, and 5-fold cross-validation was performed to assess model fit [78]. To model and estimate gene flow (migration events) among populations, TreeMix v1.13 was used under a maximum likelihood framework [79], with the number of migration events set from 0 to 10. Linkage disequilibrium (LD) decay across multiple populations was analyzed using PopLDdecay v3.40 [80]. PCA, ROH and bootstrap analyses are provided in Method S4.

### Detection of selective sweeps

Population differentiation, as measured by fixation index (FST), was calculated using VCFtools v0.1.17 [81] in sliding windows of 40 kb with a 10 kb step size. Z-transformation was applied to derive standardized ZFST values [82]. Nucleotide diversity ratio (π-ratio) analysis was performed using VCFtools v0.1.17, with nucleotide diversity (π) calculated in sliding windows of 40 kb with a 10 kb step size [83].

Cross-population Extended Haplotype Homozygosity (XP-EHH) was used as a statistic to indicate the direction of selection on alleles between two populations [84]. Phased haplotypes for each chromosome were inferred using Beagle v5.1 in conjunction with a genetic map [85]. XP EHH scores were then calculated with selscan v1.3.0 and further processed using the norm utility for standardization and windowing [86]. XP EHH scores were aggregated in non overlapping physical windows of 40 kb, and window statistics were normalized across bins defined by SNP count (20 quantile bins) [75].

Cross Population Composite Likelihood Ratio (XP-CLR) was employed to scan for selective signals [87]. A chicken genetic map was used with recombination rates of 2.8 cM/Mb for chromosomes 1 – 9 and 6.4 cM/Mb for chromosomes 10 – 28 to perform genome wide XP CLR scans between populations [88–90]. In each comparison, windows ranked in the top 5% of genome-wide ZFST, log2(π-ratio), standardized XP-EHH and XP-CLR scores were defined as candidate selective regions. Genes located within candidate selective regions were considered candidate positively selected genes (PSGs). XP-CLR parameters are provided in Method S5.

### SNP-based genome-wide association analysis

For the 224 WC chickens with complete heat-tolerance-time phenotypes, association analysis of heat-tolerance time was performed using the mixed linear model (MLM) implemented in GEMMA v0.98.4 [91] based on 10,624,662 quality-controlled SNPs. Population structure was controlled by including the first three principal components calculated from genome-wide SNPs as covariates in the model. The suggestive significance threshold was set at 1/2,535,029 (P = 3.9447 × 10⁻⁷).

To fine-map putative causal variants, summary statistics together with a local LD matrix were provided as input to FINEMAP v1.4.2 [92]. Genes were annotated within ±100 kb upstream and downstream of significant SNPs using BEDTools v2.31.1 [93] with the GRCg6a annotation file, and genome-wide visualization of fine-mapping results was generated using the ggplot2 package in R v4.4.0 [94]. In addition, the fine-mapped candidate variants rs15427043 and rs315064715 were integrated with chromatin-state annotations across 23 adult chicken tissues from the chicken regulatory element atlas generated by the Chicken GTEx project to further evaluate their potential regulatory activity [95]. Model specifications and fine-mapping details are provided in Method S6.

### Construction of reporter plasmids and dual-iuciferase reporter assays

The FBXO25 promoter region and genomic fragment containing rs15427043 were separately amplified by PCR using primers with sequences homologous to the ends of the linearized vector and co-assembled into the same pGL4.18 reporter plasmid using In-Fusion cloning.

Primer sequences are provided (Table S11). 293T cells were co-transfected with 200 ng of the pGL4.18-FBXO25 promoter reporter construct containing either the rs15427043-A or rs15427043-C allele, and 20 ng of pRL-TK as an internal control. Empty pGL4.18 vector and promoter-only constructs were included as controls. Relative luciferase activity was calculated as the ratio of firefly luciferase activity to Renilla luciferase activity. Detailed procedures are provided in Method S7.

### Serum non-targeted metabolomics analysis by LC-MS

Metabolomic profiling was performed using an ACQUITY UPLC I-Class Plus system coupled to a Q Exactive Plus high-resolution mass spectrometer with a heated electrospray ionization source. Metabolites were annotated using accurate mass, MS/MS fragmentation and isotope distribution against HMDB, LipidMaps, Metlin and in-house databases. Detailed procedures and processing parameters are provided in Method S8.

### Differential analysis of serum non-targeted metabolites

To ensure comparable temporal analysis, baseline (0 h) serum samples were retained only from individuals with corresponding post-heat-stress serum samples.

Orthogonal partial least-squares discriminant analysis (OPLS-DA) was subsequently performed to evaluate metabolic differences among heat-stress states and identify metabolites contributing to group discrimination. Model validity was evaluated using seven-fold cross-validation and 200 permutation tests. Orthogonal partial least-squares regression is a supervised multivariate method commonly used to associate metabolite abundance with phenotypic variables [96], and model explanatory ability (R²Y) and predictive performance (Q²) were used to evaluate model goodness of fit and predictive capacity [97]. Variable importance in projection (VIP) values from OPLS-DA were used to identify metabolites contributing to group separation. Differential metabolites between endpoint-reached and endpoint-free individuals were identified based on thresholds of P < 0.05 (Student’s t-test), |fold change| > 1.2, and VIP > 1.0 (including comparisons of L2 vs. D2 and L4 vs. D4).

LASSO regression was performed using the glmnet package in R v4.4.0 to identify candidate metabolite biomarkers. For validation, pre-heat-stress samples were stratified into high-heat-tolerance (C_L) and low-heat-tolerance (C_D) groups according to their subsequent heat-stress phenotypes. Model construction and biomarker evaluation are provided in Method S9.

### Multi-tissue transcriptome profiling

A total of 240 samples from four tissue types (hypothalamus, hypophysis, liver, and heart) were collected from Wenchang chickens after the heat stress experiment for RNA Seq analysis, comprising 15 individuals each from groups L2, D2, L4, and D4. After quality assessment, 219 RNA samples (60 hypothalamus, 58 hypophysis, 41 liver, and 60 heart) were retained for library construction and sequencing. Sequencing data were processed to obtain high quality clean reads, which were aligned to the chicken reference genome (GRCg6a) using HISAT2 [98]. Transcript abundance was quantified using RSEM, and raw read counts were generated for differential expression analysis. FPKM values were calculated for downstream expression visualization and correlation analyses [99]. RNA preparation and sequencing details are provided in Method S10.

### Differential expression analysis

Differential expression analysis was performed using the DESeq2 package [100]. The resulting *P*-values were adjusted for multiple testing using the Benjamini-Hochberg method to control the false discovery rate (FDR). Genes with |fold change| > 1.5 and an FDR-adjusted *P*-value (q-value) < 0.05 were defined as differentially expressed genes (DEGs).

### Weighted gene co-expression network analysis

To identify gene sets associated with heat-stress status and key serum metabolites across the four tissues, co-expression network analysis was conducted using the WGCNA package [101] in R v4.4.0. Network parameters are provided in Method S11.

### Molecular network construction of module hub genes

By integrating gene correlation weights, gene connectivity and differential expression status, we constructed molecular co-expression regulatory networks of hub genes based on modules significantly associated with heat-tolerance status across four tissues. Cytoscape v3.10 [102] was used to visualise the molecular networks.

### Functional enrichment analysis

Gene Ontology functional enrichment analysis and Kyoto Encyclopedia of Genes and Genomes (KEGG) pathway enrichment analysis of the candidate genes were performed using the R package clusterProfiler [103], with the annotation information of *Gallus gallus* used as the species background. Gene Ontology terms and KEGG pathways with a P value < 0.05 were considered significantly enriched.

### siRNA interference assay in HD11 macrophage cell line

Chicken HD11 macrophages were used for siRNA interference assays to knock down the expression of candidate genes. Candidate gene-specific siRNAs were synthesized by Qingke Biotechnology Co., Ltd., and the sequences are provided (Table S12). Three biological replicates were included for each treatment group. After 48 h of siRNA interference, cells were subjected to heat-stress treatment. For the heat-stress group, the medium was replaced with PBS prewarmed to 42 °C, and cells were incubated at 42 °C with 5% CO₂ for 2 h. For the control group, the medium was replaced with PBS prewarmed to 37 °C, and cells were treated in parallel at 37 °C. Gene expression levels were subsequently quantified by quantitative real-time PCR (qRT-PCR) using gene-specific primers (Table S13). Transfection and sample collection are provided in Method S12.

### Cell-based assays for FBXO25-mediated JUN degradation

Chicken embryonic fibroblast DF-1 cells were obtained from the Cell Bank of the Chinese Academy of Sciences and cultured in Dulbecco’s modified Eagle’s medium (DMEM) supplemented with 10% fetal bovine serum (FBS, Gibco) and 1% penicillin-streptomycin (Gibco). The coding sequences of chicken FBXO25 and JUN were amplified from a spleen cDNA library by PCR using high-fidelity DNA polymerase and cloned into the pcDNA3.1 expression vector. The HA-tagged ubiquitin construct (HA-Ub) was inserted into the pBI-CMV vector. Where indicated, cells were treated with 1 μM MG132 for 4 h after transfection.

For immunoblotting, whole-cell lysates or immunoprecipitated samples were separated by SDS-PAGE and transferred onto polyvinylidene fluoride membranes (Millipore). Detailed information on antibodies and reagents is provided (Table S14). Detailed procedures are provided in Method S13.

### Cross-species analysis of *FBXO25* regulation in heat-stress responses

Human genomic data were obtained from the expanded 1000 Genomes Project [30], comprising 3,202 individuals from 26 populations assigned to 24 representative geographic locations (Table S15). Human *FBXO25* cis-eQTL data were obtained from the GTEx Portal [31], including tissue-specific effect sizes and allele information (Table S16). Pig genomic data were obtained from a published resource of 2,445 pigs [32], from which 751 individuals representing 64 local populations were included (Table S17). Pig *FBXO25* cis-eQTL data were obtained from PigGTEx [33] (Table S18). Mean annual temperature for 1970–2000 at each representative geographic location was obtained from WorldClim [104].

For each cis-eQTL, population-specific ALT allele frequencies were matched to the mean annual temperatures of the corresponding representative locations and assessed using Spearman’s rank correlation. Associations were considered consistent with the predicted direction of the chicken heat-tolerance model when the ALT allele was associated with lower *FBXO25* expression (effect size < 0) and increased in frequency with temperature (Spearman ρ > 0). *P* < 0.05 was considered statistically significant.

### Statistical analysis and data visualization

Data are presented as the mean ± standard deviation (mean ± SD), unless otherwise stated. Survival analysis was performed using the survival package in R v4.4.0, with the heat-stress endpoint treated as the event of interest [105]. Kaplan–Meier curves were generated to evaluate the time to endpoint attainment, and differences between survival curves were assessed using the log-rank test. For comparisons between two groups, two-sided independent-samples Student’s *t*-tests were used unless otherwise specified. For comparisons among three or more groups, the Kruskal–Wallis test [106] was applied, followed by Dunn’s multiple comparisons test for pairwise comparisons. Correlations were assessed using either Pearson’s correlation or Spearman’s rank correlation, as specified for each analysis. Multiple-testing correction was performed using the false discovery rate (FDR) method where applicable. Statistical significance was defined as *P* < 0.05, with significance levels indicated as follows: *P* < 0.05, ** *P* < 0.01, and *** *P* < 0.001. The statistical test applied and the sample size (*n*) for each analysis are specified in the corresponding figure legends. Unless otherwise stated, statistical analyses and data visualizations were performed using R v4.4.0.

## Declarations

### Ethics approval and consent to participate

All experimental procedures with broilers were performed according to the Guidelines for Experimental Animals established by the Ministry of Science and Technology (Beijing, China). Ethical approval on animal survival was given by the animal welfare and ethics committee of the Institute of Animal Sciences (IAS), Chinese Academy of Agricultural Sciences (CAAS, Beijing, China) with the following reference number: IAS2020–83.

### Consent for publication

All authors have consented to publication.

### Data availability

The metabolomics data generated in this study have been deposited in the OMIX database of the China National Center for Bioinformation (CNCB) under accession number OMIX019627 (https://ngdc.cncb.ac.cn/omix/). The whole-genome resequencing data from multiple chicken populations and Wenchang chickens have been deposited in the Genome Sequence Archive (GSA) of the National Genomics Data Center (NGDC) under accession numbers CRA049061(https://ngdc.cncb.ac.cn/gsa/s/606vwi89) and CRA048976(https://ngdc.cncb.ac.cn/gsa/s/f7s1wiGm), respectively. The RNA-seq data have also been deposited in the GSA under accession number CRA048257(https://ngdc.cncb.ac.cn/gsa/s/M0fEjL7z). All these datasets are associated with BioProject PRJCA071478. The whole-genome resequencing data from Guangming No. 2 broilers are available in the GSA under accession number CRA024555 (BioProject PRJCA038233). The genomic data used for independent validation were obtained from the publicly available Global Chicken Genome Project (Chicken2K), led by the Kunming Institute of Zoology, Chinese Academy of Sciences (BioProject PRJCA002606). Additional data supporting the findings of this study are available from the corresponding authors upon reasonable request.

### Authors’ contributions

Conceptualization: Q.W. and G.Z. Data curation: Y.W. Formal analysis: Y.W. Investigation: Y.W., H.G., and X.L. performed the molecular and cellular experiments; Y.W., H.G., X.L., J.Z. (Jin Zhang), and Z.W. participated in experimental investigations; Y.W., H.G., X.L., X.W., Z.W., J.Z. (Jin Zhang), J.Z. (Jumei Zheng), and M.D. participated in animal husbandry and sample collection. Writing – original draft: Y.W. Writing – review & editing: Q.W., G.Z., C.O., S.L., and J.W. Supervision: Q.W. and G.Z. Funding acquisition: G.Z.

## Acknowledgements

We would like to express our sincere gratitude to Professor Mingshan Wang from the Kunming Institute of Zoology, Chinese Academy of Sciences (CAS), Yunnan, China, for his constructive suggestions on this study and for his critical review and revision of the initial draft of the manuscript. We also thank the staff of Hainan Tanniu Wenchang Chicken Co., Ltd. (Hainan, China) for their assistance in phenotype collection and sampling. We acknowledge BGI Genomics Co., Ltd. (Shenzhen, China) for providing the whole-genome resequencing services. We are also grateful to OE Biotech Company (Shanghai, China) for their support in metabolomics detection and RNA-seq services.

## References

1. Hu JY, Mohammed AA, Murugesan GR, Cheng HW: Effect of a synbiotic supplement as an antibiotic alternative on broiler skeletal, physiological, and oxidative parameters under heat stress. Poult Sci 2022, 101:101769.

2. Sun S, Li B, Wu M, Deng Y, Li J, Xiong Y, He S: Effect of dietary supplemental vitamin C and betaine on the growth performance, humoral immunity, immune organ index, and antioxidant status of broilers under heat stress. Trop Anim Health Prod 2023, 55:96.

3. Wasti S, Sah N, Mishra B: Impact of Heat Stress on Poultry Health and Performances, and Potential Mitigation Strategies. Animals (Basel) 2020, 10.

4. Kumar M, Ratwan P, Dahiya SP, Nehra AK: Climate change and heat stress: Impact on production, reproduction and growth performance of poultry and its mitigation using genetic strategies. J Therm Biol 2021, 97:102867.

5. Farag MR, Alagawany M: Physiological alterations of poultry to the high environmental temperature. J Therm Biol 2018, 76:101–106.

6. St-Pierre NR, Cobanov B, Schnitkey G: Economic Losses from Heat Stress by US Livestock Industries1. Journal of Dairy Science 2003, 86:E52–E77.

7. Bohler MW, Chowdhury VS, Cline MA, Gilbert ER: Heat Stress Responses in Birds: A Review of the Neural Components. Biology (Basel) 2021, 10.

8. Huang Y, Cai H, Han Y, Yang P: Mechanisms of Heat Stress on Neuroendocrine and Organ Damage and Nutritional Measures of Prevention and Treatment in Poultry. Biology (Basel) 2024, 13.

9. Oluwagbenga EM, Fraley GS: Heat stress and poultry production: a comprehensive review. Poult Sci 2023, 102:103141.

10. Nawaz AH, Amoah K, Leng QY, Zheng JH, Zhang WL, Zhang L: Poultry Response to Heat Stress: Its Physiological, Metabolic, and Genetic Implications on Meat Production and Quality Including Strategies to Improve Broiler Production in a Warming World. Front Vet Sci 2021, 8:699081.

11. Li Q, Zhou H, Ouyang J, Guo S, Zheng J, Li G: Effects of dietary tryptophan supplementation on body temperature, hormone, and cytokine levels in broilers exposed to acute heat stress. Trop Anim Health Prod 2022, 54:164.

12. Carravieri A, Muller MS, Yoda K, Hayama S, Yamamoto M: Dominant Parasympathetic Modulation of Heart Rate and Heart Rate Variability in a Wild-Caught Seabird. Physiol Biochem Zool 2016, 89:263–276.

13. Kim DH, Lee YK, Lee SD, Kim SH, Lee KW: Physiological and behavioral responses of laying hens exposed to long-term high temperature. J Therm Biol 2021, 99:103017.

14. Hata A, Nunome M, Suwanasopee T, Duengkae P, Chaiwatana S, Chamchumroon W, Suzuki T, Koonawootrittriron S, Matsuda Y, Srikulnath K: Origin and evolutionary history of domestic chickens inferred from a large population study of Thai red junglefowl and indigenous chickens. Sci Rep 2021, 11:2035.

15. Wang MS, Thakur M, Peng MS, Jiang Y, Frantz LAF, Li M, Zhang JJ, Wang S, Peters J, Otecko NO, et al: 863 genomes reveal the origin and domestication of chicken. Cell Res 2020, 30:693–701.

16. Kanginakudru S, Metta M, Jakati RD, Nagaraju J: Genetic evidence from Indian red jungle fowl corroborates multiple domestication of modern day chicken. BMC Evol Biol 2008, 8:174.

17. Renaudeau D, Collin A, Yahav S, de Basilio V, Gourdine JL, Collier RJ: Adaptation to hot climate and strategies to alleviate heat stress in livestock production. Animal 2012, 6:707–728.

18. Duangjinda M, Tunim S, Duangdaen C, Boonkum W: Hsp70 Genotypes and Heat Tolerance of Commercial and Native Chickens Reared in Hot and Humid Conditions. Brazilian Journal of Poultry Science 2017, 19.

19. Adu-Asiamah P, Zhang Y, Amoah K, Leng QY, Zheng JH, Yang H, Zhang WL, Zhang L: Evaluation of physiological and molecular responses to acute heat stress in two chicken breeds. Animal 2021, 15:100106.

20. Xu Y, Lai X, Li Z, Zhang X, Luo Q: Effect of chronic heat stress on some physiological and immunological parameters in different breed of broilers. Poult Sci 2018, 97:4073–4082.

21. Khondowe P, Mutayoba B, Muhairwa A, Phiri E: Effects of heat stress and a low energy diet on blood parameters and liver hsp70 and iNOS gene expressions in local chickens. Vet Anim Sci 2021, 14:100221.

22. Ai H, Fang X, Yang B, Huang Z, Chen H, Mao L, Zhang F, Zhang L, Cui L, He W, et al: Adaptation and possible ancient interspecies introgression in pigs identified by whole-genome sequencing. Nat Genet 2015, 47:217–225.

23. Rachman MP, Bamidele O, Dessie T, Smith J, Hanotte O, Gheyas AA: Genomic analysis of Nigerian indigenous chickens reveals their genetic diversity and adaptation to heat-stress. Sci Rep 2024, 14:2209.

24. Shi S, Shao D, Yang L, Liang Q, Han W, Xue Q, Qu L, Leng L, Li Y, Zhao X, et al: Whole genome analyses reveal novel genes associated with chicken adaptation to tropical and frigid environments. J Adv Res 2023, 47:13–25.

25. Peters J, Lebrasseur O, Irving-Pease EK, Paxinos PD, Best J, Smallman R, Callou C, Gardeisen A, Trixl S, Frantz L, et al: The biocultural origins and dispersal of domestic chickens. Proc Natl Acad Sci U S A 2022, 119:e2121978119.

26. Gu J, Liang Q, Liu C, Li S: Genomic Analyses Reveal Adaptation to Hot Arid and Harsh Environments in Native Chickens of China. Front Genet 2020, 11:582355.

27. Zhao X, Zhang J, Wen J, Zhang X, Li H, Wang H, Zhu T, Nie C, Li X, Yang W, et al: Genome-environment association analysis reveals climate-driven adaptation of chickens. Genet Sel Evol 2025, 57:43.

28. Teixeira FR, Manfiolli AO, Soares CS, Baqui MM, Koide T, Gomes MD: The F-box protein FBXO25 promotes the proteasome-dependent degradation of ELK-1 protein. J Biol Chem 2013, 288:28152–28162.

29. Teixeira FR, Yokoo S, Gartner CA, Manfiolli AO, Baqui MM, Assmann EM, Maragno AL, Yu H, de Lanerolle P, Kobarg J, et al: Identification of FBXO25-interacting proteins using an integrated proteomics approach. Proteomics 2010, 10:2746–2757.

30. Byrska-Bishop M, Evani US, Zhao X, Basile AO, Abel HJ, Regier AA, Corvelo A, Clarke WE, Musunuri R, Nagulapalli K, et al: High-coverage whole-genome sequencing of the expanded 1000 Genomes Project cohort including 602 trios. Cell 2022, 185:3426–3440 e3419.

31. Consortium GT: The GTEx Consortium atlas of genetic regulatory effects across human tissues. Science 2020, 369:1318–1330.

32. Wu Z, Gui L, Hu J, Chen X, Zhang Z, Gao J, Liu W, Huang L: The influence of structural variants from 2445 pigs on gene expression and complex traits. Nat Commun 2026, 17.

33. Teng J, Gao Y, Yin H, Bai Z, Liu S, Zeng H, Pig GC, Bai L, Cai Z, Zhao B, et al: A compendium of genetic regulatory effects across pig tissues. Nat Genet 2024, 56:112–123.

34. Maragno AL, Baqui MM, Gomes MD: FBXO25, an F-box protein homologue of atrogin-1, is not induced in atrophying muscle. Biochim Biophys Acta 2006, 1760:966–972.

35. Manfiolli AO, Maragno AL, Baqui MM, Yokoo S, Teixeira FR, Oliveira EB, Gomes MD: FBXO25-associated nuclear domains: a novel subnuclear structure. Mol Biol Cell 2008, 19:1848–1861.

36. Baumann U, Fernandez-Saiz V, Rudelius M, Lemeer S, Rad R, Knorn AM, Slawska J, Engel K, Jeremias I, Li Z, et al: Disruption of the PRKCD-FBXO25-HAX-1 axis attenuates the apoptotic response and drives lymphomagenesis. Nat Med 2014, 20:1401–1409.

37. Cleveland BM, Evenhuis JP: Molecular characterization of atrogin-1/F-box protein-32 (FBXO32) and F-box protein-25 (FBXO25) in rainbow trout (Oncorhynchus mykiss): Expression across tissues in response to feed deprivation. Comp Biochem Physiol B Biochem Mol Biol 2010, 157:248–257.

38. Lu Z, He X, Ma B, Zhang L, Li J, Jiang Y, Zhou G, Gao F: Serum metabolomics study of nutrient metabolic variations in chronic heat-stressed broilers. Br J Nutr 2018, 119:771–781.

39. An B, Liu P, Yang Z, Ying F, Liu D, Wen J, Zhao G: Integrative transcriptomics and metabolomics reveal neuroendocrine-lipid crosstalk and adenosine signaling in broiler under heat stress. BMC Genomics 2025, 26:699.

40. Hannun YA, Obeid LM: Principles of bioactive lipid signalling: lessons from sphingolipids. Nat Rev Mol Cell Biol 2008, 9:139–150.

41. Meng H, Yuan Y, Lee VM: Loss of sphingosine kinase 1/S1P signaling impairs cell growth and survival of neurons and progenitor cells in the developing sensory ganglia. PLoS One 2011, 6:e27150.

42. Shen X, Miao S, Zhang Y, Guo X, Li W, Mao X, Zhang Q: Stearic acid metabolism in human health and disease. Clin Nutr 2025, 44:222–238.

43. Gomes KP, Korodimas J, Liu E, Patel N, Yang X, Goruk S, Munhoz J, Field CJ, Gibson SB: Saturated fatty acids induce lipotoxicity in lymphatic endothelial cells contributing to secondary lymphedema development. EMBO Mol Med 2025, 17:2384–2408.

44. He X, Ma B, Zhang L, Gao F: Identification of Differentially Expressed Genes in the Hypothalamus of Broilers Under Heat Stress Using Transcriptome Analysis. Animals (Basel) 2025, 15.

45. Sun H, Jiang R, Xu S, Zhang Z, Xu G, Zheng J, Qu L: Transcriptome responses to heat stress in hypothalamus of a meat-type chicken. J Anim Sci Biotechnol 2015, 6:6.

46. Lan X, Hsieh JC, Schmidt CJ, Zhu Q, Lamont SJ: Liver transcriptome response to hyperthermic stress in three distinct chicken lines. BMC Genomics 2016, 17:955.

47. Yan J, Bao E, Yu J: Heat shock protein 60 expression in heart, liver and kidney of broilers exposed to high temperature. Res Vet Sci 2009, 86:533–538.

48. Qiu XB, Shao YM, Miao S, Wang L: The diversity of the DnaJ/Hsp40 family, the crucial partners for Hsp70 chaperones. Cell Mol Life Sci 2006, 63:2560–2570.

49. Dragovic Z, Broadley SA, Shomura Y, Bracher A, Hartl FU: Molecular chaperones of the Hsp110 family act as nucleotide exchange factors of Hsp70s. EMBO J 2006, 25:2519–2528.

50. Radons J: The human HSP70 family of chaperones: where do we stand? Cell Stress Chaperones 2016, 21:379–404.

51. Boelens WC: Structural aspects of the human small heat shock proteins related to their functional activities. Cell Stress Chaperones 2020, 25:581–591.

52. Murugesan S, Ullengala R, Amirthalingam V: Heat Shock Protein and Thermal Stress in Chicken. In; 2017: 179–193

53. Hasan Siddiqui S, Kang D, Park J, Choi HW, Shim K: Acute Heat Stress Induces the Differential Expression of Heat Shock Proteins in Different Sections of the Small Intestine of Chickens Based on Exposure Duration. Animals (Basel) 2020, 10.

54. Wang X, Chao X, Zhang W, Zhang X, Wu J, Ye C, Ma X, Fan Z, Liu M, Fang C, Luo Q: Heat Stress Influences Immunity Through DUSP1 and HSPA5 Mediated Antigen Presentation in Chickens. Animals (Basel) 2025, 15.

55. Cui H, Li X, Han C, Wang QE, Wang H, Ding HF, Zhang J, Yan C: The Stress-responsive Gene ATF3 Mediates Dichotomous UV Responses by Regulating the Tip60 and p53 Proteins. J Biol Chem 2016, 291:10847–10857.

56. Shan J, Lopez MC, Baker HV, Kilberg MS: Expression profiling after activation of amino acid deprivation response in HepG2 human hepatoma cells. Physiol Genomics 2010, 41:315–327.

57. Li G, Qin Y, Cheng Z, Cheng X, Wang R, Luo X, Zhao Y, Zhang D, Li G: Gpx3 and Egr1 Are Involved in Regulating the Differentiation Fate of Cardiac Fibroblasts under Pressure Overload. Oxid Med Cell Longev 2022, 2022:3235250.

58. Teixeira FR, Manfiolli AO, Vieira NA, Medeiros AC, Coelho PO, Santiago Guimaraes D, Schechtman D, Gomes MD: FBXO25 regulates MAPK signaling pathway through inhibition of ERK1/2 phosphorylation. Arch Biochem Biophys 2017, 621:38–45.

59. Tzschentke B, Basta D: Development of hypothalamic neuronal thermosensitivity in birds during the perinatal period. Journal of Thermal Biology 2000, 25:119–123.

60. Tzschentke B, Basta D: Early development of neuronal hypothalamic thermosensitivity in birds: influence of epigenetic temperature adaptation. Comp Biochem Physiol A Mol Integr Physiol 2002, 131:825–832.

61. Wang Z, Li S, Yao JW, Tang C, Jiao HC, Wang XJ, Lin H, Zhao JP: Differential expressions of hypothalamic thermosensitive TRP ion channels may underlie the posthatching ontogeny of brain cooling capacity in broiler chickens. Poult Sci 2023, 102:102782.

62. He X, Lu Z, Ma B, Zhang L, Li J, Jiang Y, Zhou G, Gao F: Chronic heat stress alters hypothalamus integrity, the serum indexes and attenuates expressions of hypothalamic appetite genes in broilers. J Therm Biol 2019, 81:110–117.

63. Mujahid A, Sato K, Akiba Y, Toyomizu M: Acute heat stress stimulates mitochondrial superoxide production in broiler skeletal muscle, possibly via downregulation of uncoupling protein content. Poult Sci 2006, 85:1259–1265.

64. Zheng HT, Zhuang ZX, Chen CJ, Liao HY, Chen HL, Hsueh HC, Chen CF, Chen SE, Huang SY: Effects of acute heat stress on protein expression and histone modification in the adrenal gland of male layer-type country chickens. Sci Rep 2021, 11:6499.

65. Li H, Liu Y, Gu Z, Li L, Liu Y, Wang L, Su L: p38 MAPK-MK2 pathway regulates the heat-stress-induced accumulation of reactive oxygen species that mediates apoptotic cell death in glial cells. Oncol Lett 2018, 15:775–782.

66. Weng Q, Liu Z, Li B, Liu K, Wu W, Liu H: Oxidative Stress Induces Mouse Follicular Granulosa Cells Apoptosis via JNK/FoxO1 Pathway. PLoS One 2016, 11:e0167869.

67. Simonson MS, Jones JM, Dunn MJ: Differential regulation of fos and jun gene expression and AP-1 cis-element activity by endothelin isopeptides. Possible implications for mitogenic signaling by endothelin. J Biol Chem 1992, 267:8643–8649.

68. Wisdom R, Johnson RS, Moore C: c-Jun regulates cell cycle progression and apoptosis by distinct mechanisms. EMBO J 1999, 18:188–197.

69. Sawai M, Ishikawa Y, Ota A, Sakurai H: The proto-oncogene JUN is a target of the heat shock transcription factor HSF1. FEBS J 2013, 280:6672–6680.

70. Chen S, Zhou Y, Chen Y, Gu J: fastp: an ultra-fast all-in-one FASTQ preprocessor. Bioinformatics 2018, 34:i884–i890.

71. Li H, Durbin R: Fast and accurate short read alignment with Burrows-Wheeler transform. Bioinformatics 2009, 25:1754–1760.

72. Li H, Handsaker B, Wysoker A, Fennell T, Ruan J, Homer N, Marth G, Abecasis G, Durbin R, Genome Project Data Processing S: The Sequence Alignment/Map format and SAMtools. Bioinformatics 2009, 25:2078–2079.

73. McKenna A, Hanna M, Banks E, Sivachenko A, Cibulskis K, Kernytsky A, Garimella K, Altshuler D, Gabriel S, Daly M, DePristo MA: The Genome Analysis Toolkit: a MapReduce framework for analyzing next-generation DNA sequencing data. Genome Res 2010, 20:1297–1303.

74. Chang CC, Chow CC, Tellier LC, Vattikuti S, Purcell SM, Lee JJ: Second-generation PLINK: rising to the challenge of larger and richer datasets. Gigascience 2015, 4:7.

75. Browning BL, Tian X, Zhou Y, Browning SR: Fast two-stage phasing of large-scale sequence data. Am J Hum Genet 2021, 108:1880–1890.

76. Browning BL, Zhou Y, Browning SR: A One-Penny Imputed Genome from Next-Generation Reference Panels. Am J Hum Genet 2018, 103:338–348.

77. Tamura K, Stecher G, Kumar S: MEGA11: Molecular Evolutionary Genetics Analysis Version 11. Mol Biol Evol 2021, 38:3022–3027.

78. Alexander DH, Novembre J, Lange K: Fast model-based estimation of ancestry in unrelated individuals. Genome Res 2009, 19:1655–1664.

79. Pickrell JK, Pritchard JK: Inference of population splits and mixtures from genome-wide allele frequency data. PLoS Genet 2012, 8:e1002967.

80. Zhang C, Dong SS, Xu JY, He WM, Yang TL: PopLDdecay: a fast and effective tool for linkage disequilibrium decay analysis based on variant call format files. Bioinformatics 2019, 35:1786–1788.

81. Danecek P, Auton A, Abecasis G, Albers CA, Banks E, DePristo MA, Handsaker RE, Lunter G, Marth GT, Sherry ST, et al: The variant call format and VCFtools. Bioinformatics 2011, 27:2156–2158.

82. Rubin CJ, Zody MC, Eriksson J, Meadows JR, Sherwood E, Webster MT, Jiang L, Ingman M, Sharpe T, Ka S, et al: Whole-genome resequencing reveals loci under selection during chicken domestication. Nature 2010, 464:587–591.

83. Yue YX, Zhang X, Zhai B, Zhang ZH, Li YJ, Li ZJ, Kang XT, Li H, Wang KJ, Li WT, et al: Whole-genome resequencing revealed genetic structure and specific breed identification loci of Ningxia Jingyuan chicken breed (Gallus gallus). BMC Genomics 2025, 26:772.

84. Sabeti PC, Varilly P, Fry B, Lohmueller J, Hostetter E, Cotsapas C, Xie X, Byrne EH, McCarroll SA, Gaudet R, et al: Genome-wide detection and characterization of positive selection in human populations. Nature 2007, 449:913–918.

85. Browning SR, Browning BL: Rapid and accurate haplotype phasing and missing-data inference for whole-genome association studies by use of localized haplotype clustering. Am J Hum Genet 2007, 81:1084–1097.

86. Szpiech ZA, Hernandez RD: selscan: an efficient multithreaded program to perform EHH-based scans for positive selection. Mol Biol Evol 2014, 31:2824–2827.

87. Chen H, Patterson N, Reich D: Population differentiation as a test for selective sweeps. Genome Res 2010, 20:393–402.

88. Fu W, Lee WR, Abasht B: Detection of genomic signatures of recent selection in commercial broiler chickens. BMC Genet 2016, 17:122.

89. Fu W, Dekkers JC, Lee WR, Abasht B: Linkage disequilibrium in crossbred and pure line chickens. Genet Sel Evol 2015, 47:11.

90. Kim J, Hanotte O, Mwai OA, Dessie T, Bashir S, Diallo B, Agaba M, Kim K, Kwak W, Sung S, et al: The genome landscape of indigenous African cattle. Genome Biol 2017, 18:34.

91. Zhou X, Stephens M: Genome-wide efficient mixed-model analysis for association studies. Nat Genet 2012, 44:821–824.

92. Benner C, Spencer CC, Havulinna AS, Salomaa V, Ripatti S, Pirinen M: FINEMAP: efficient variable selection using summary data from genome-wide association studies. Bioinformatics 2016, 32:1493–1501.

93. Quinlan AR, Hall IM: BEDTools: a flexible suite of utilities for comparing genomic features. Bioinformatics 2010, 26:841–842.

94. Wickham H: Ggplot2 : elegant graphics for data analysis. New York, NY: Springer Science+Business Media, LLC; 2016.

95. Pan Z, Wang Y, Wang M, Wang Y, Zhu X, Gu S, Zhong C, An L, Shan M, Damas J, et al: An atlas of regulatory elements in chicken: A resource for chicken genetics and genomics. Sci Adv 2023, 9:eade1204.

96. Wiklund S, Johansson E, Sjostrom L, Mellerowicz EJ, Edlund U, Shockcor JP, Gottfries J, Moritz T, Trygg J: Visualization of GC/TOF-MS-based metabolomics data for identification of biochemically interesting compounds using OPLS class models. Anal Chem 2008, 80:115–122.

97. Chen L, Ding H, Zhu Y, Guo Y, Tang Y, Xie K, Zhang G, Dai G, Gao Y, Zhang T: Untargeted and targeted metabolomics identify metabolite biomarkers for Salmonella enteritidis in chicken meat. Food Chem 2023, 409:135294.

98. Kim D, Paggi JM, Park C, Bennett C, Salzberg SL: Graph-based genome alignment and genotyping with HISAT2 and HISAT-genotype. Nat Biotechnol 2019, 37:907–915.

99. Li B, Dewey CN: RSEM: accurate transcript quantification from RNA-Seq data with or without a reference genome. BMC Bioinformatics 2011, 12:323.

100. Love MI, Huber W, Anders S: Moderated estimation of fold change and dispersion for RNA-seq data with DESeq2. Genome Biol 2014, 15:550.

101. Langfelder P, Horvath S: WGCNA: an R package for weighted correlation network analysis. BMC Bioinformatics 2008, 9:559.

102. Shannon P, Markiel A, Ozier O, Baliga NS, Wang JT, Ramage D, Amin N, Schwikowski B, Ideker T: Cytoscape: a software environment for integrated models of biomolecular interaction networks. Genome Res 2003, 13:2498–2504.

103. Wu T, Hu E, Xu S, Chen M, Guo P, Dai Z, Feng T, Zhou L, Tang W, Zhan L, et al: clusterProfiler 4.0: A universal enrichment tool for interpreting omics data. Innovation (Camb) 2021, 2:100141.

104. Fick SE, Hijmans RJ: WorldClim 2: new 1-km spatial resolution climate surfaces for global land areas. International Journal of Climatology 2017, 37:4302–4315.

105. Kaplan EL, Meier P: Nonparametric Estimation from Incomplete Observations. Journal of the American Statistical Association 1958, 53:457–481.

106. McKight PE, Najab J: Kruskal-Wallis Test. In The Corsini Encyclopedia of Psychology. 1–1

